# Identification, Classification and Mapping of Hair Morphotypes in the Legs of *Apis mellifera*: A Comparative Study Across Castes

**DOI:** 10.64898/2026.12.15.774299

**Authors:** I. Chavez Martinez, J. Monroe, R. Duong, H. Emady, C. A. Penick, D. Bhate

## Abstract

The hairs on the legs of honey bees are remarkably diverse in their morphology and implicated in a range of functions including pollen collection and grooming, cleaning, and sensing. While much work has been done to study these morphotypes in *Apis mellifera*, there has been little prior work that comprehensively identifies and classifies them, and none that maps them to specific legs and leg segments – this is the emphasis of this work. A detailed study using Scanning Electron Microscopy (SEM) that generated over a thousand images was used to identify nine distinct hair morphotypes in all three castes on the legs of *A. mellifera*, and develop maps showing their distribution across the medial and lateral fore-, mid- and hindlegs. A comparative analysis across the worker, queen and drone bees was also performed, identifying insights about the functional basis for these morphotypes and implications for abstracting bio-inspired design principles for use in engineering applications.

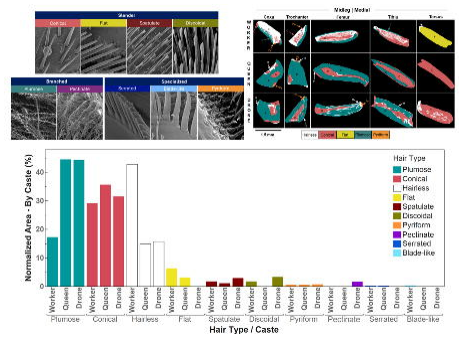

**Highlights:**

- Develops a design-oriented classification of hairs on the legs of *Apis mellifera*, identifying 9 distinct hair morphotypes, two for the first time
- First spatial mapping and quantification of hair morphology types on the legs of *Apis mellifera* across all three castes
- Provides the largest-ever SEM image library of *Apis mellifera* leg hair, with over 1000 images, revealing microscale features in hairs across different castes, legs, and segments

## 1. Introduction

The hairs (or setae) on bees, and their varied morphologies, collectively represent one of their defining characteristics – in fact, with some exceptions, the presence of branched hairs somewhere on their bodies distinguishes bees from wasps [1]. Bees evolved from predatory wasp ancestors approximately 120 million years ago, coinciding with a dietary shift from arthropod prey to pollen as the primary protein source for developing larvae [2]. Branched hairs are particularly well suited for collecting and retaining pollen [3], [4], [5], but bee hairs serve a variety of other functions, including heat retention and thermoregulation [6], [7], the reflection of solar radiation [8], [9], and mechanosensory function [10], [11], [12]. Previous studies of honey bees and bumble bees have revealed considerable diversity in hair morphology, including differences in branching patterns, length, and anatomical distribution [7], [10], [13], [14]. However, a comprehensive classification of these hair types and their spatial distribution across the body, including variation among castes, remains incomplete, limiting our understanding of how hair morphology relates to its diverse functions.

This study focuses on the western honey bee *Apis mellifera,* whose body is almost entirely covered with hair (see Figure 1), with at least one estimate stating that the worker honey bee has millions of hairs on its body [14]. Historically, honey bee hairs are classified into two main types: branched (plumose) and unbranched (slender) [15]. Several studies have imaged and measured features on these hairs, finding their length typically ranges from 50 µm to 400 µm for branched hair and 10 µm to 600 µm for unbranched hair [15], [16]. The former tend to be mainly observed on the thorax and abdomen [17], [18], [19], while the latter are widely distributed all over the body, including on the eyes and legs [20], [21], [22]. Khan and Liu [13] recently isolated individual hair by sampling across the body of the *A. mellifera* and imaging with Scanning Electron Microscopy (SEM) (see Figure 2) and identified a wide variety of branching morphologies and lengths. They also identified a sub-type of slender hairs with a triangular tip, shown in Figure 2d. Related work in bumble bees (*Bombus* spp.) has developed a more detailed classification of setal morphologies, identifying distinct plumose, spinulate, pectinate, dendritic, and simple hairs with characteristic distributions across the body [10]. A comparable anatomical classification of honey bee hairs remains incomplete, particularly with respect to their spatial distribution and variation among castes.

**Figure 1.**
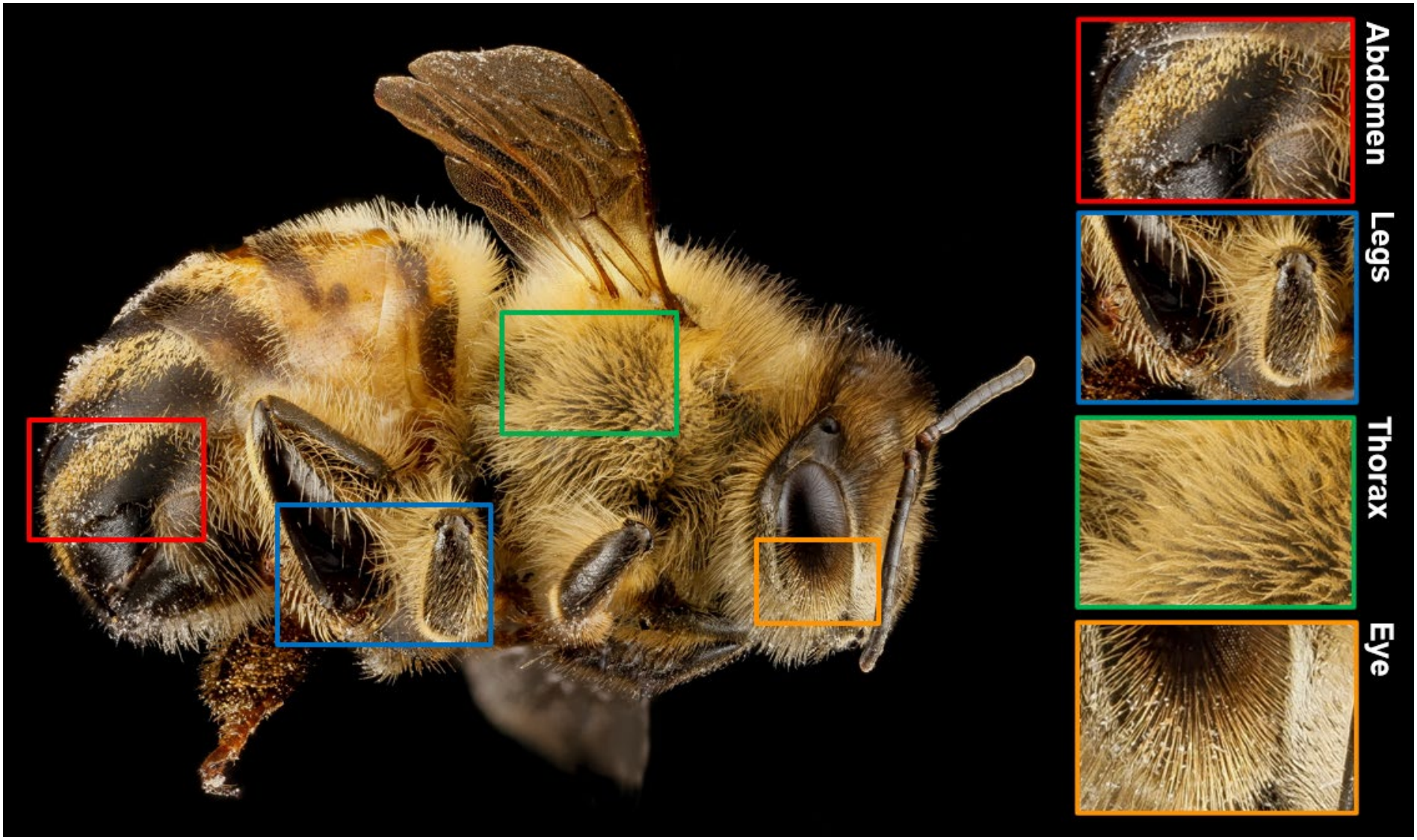
The body of the *Apis mellifera* worker is covered with hair on nearly its entire body, but with variations in morphotype and density - modified from a public domain image provided by the U.S. Geological Survey Bee Lab.

**Figure 2.**
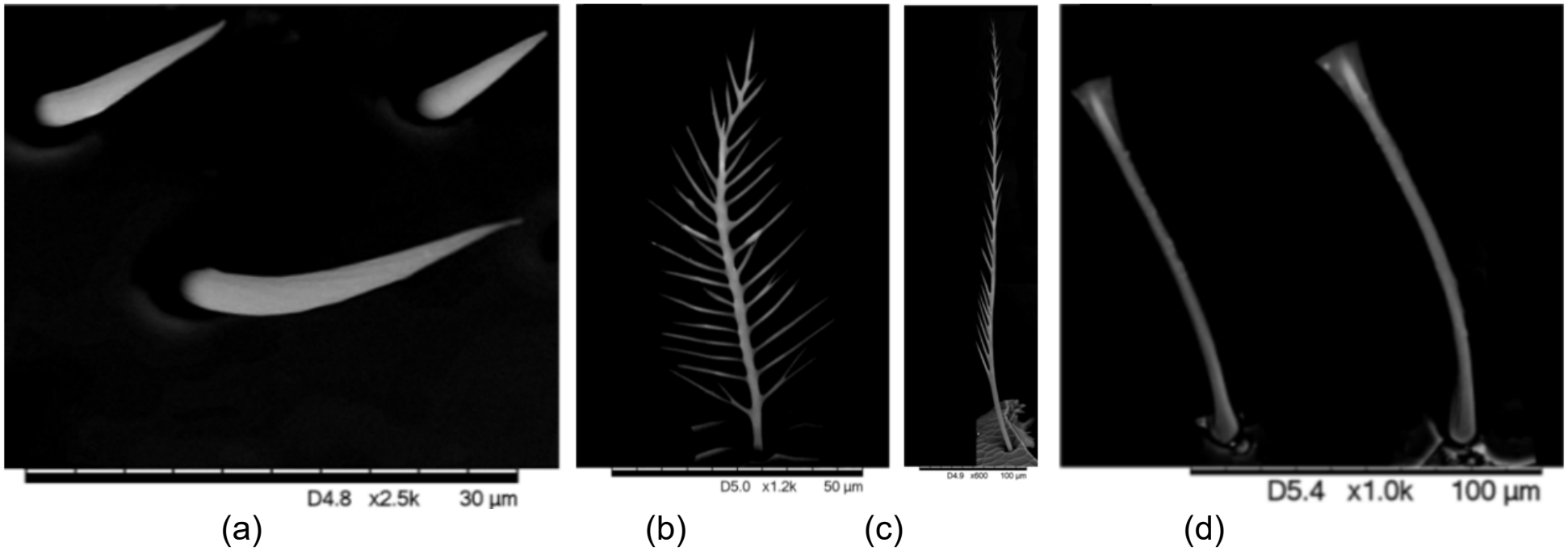
SEM images of different types of hairs reported by Kyan and Liu [13] on the *Apis mellifera*: (a) slender, (b) short branch, (c) long branch, and (d) slender hair with triangular tips, reproduced here under a CC BY 4.0 license (https://creativecommons.org/licenses/by/4.0/)

We focus specifically on the legs of *A. mellifera* because of their central role in pollen collection and transport. Honey bees rank as the most frequent pollinator for crops worldwide and are pollen generalists [23]. Further, most of the interactions of *Apis mellifera* with pollen transfer, trapping, harvesting, and transporting are handled by its legs. It is also reasonable to suppose that this generalist ability is enabled, at least in part, by a diversity of hair morphologies and a functionally adapted distribution of these hairs on their legs. The interest of this work in examining all three castes—worker, drone and queen—is motivated by the fact that only the worker bee is involved in pollen collection, and as a result it is reasonable to expect differences in hair type and distribution when comparing legs of the three castes, which may help in isolating structure-function relationships for the different hair morphotypes.

This work, beyond being driven by scientific curiosity, is also motivated by the field of bio-inspired design [24]. There have been few attempts to replicate biological hair-like morphologies in engineering applications. Most attempts that have been conducted have been limited to the slender, cylindrical form of hair [25]. By formally classifying hair morphotypes from a designer’s perspective, this work hopes to inspire the computational design and manufacturing of a wide range of hair-like material geometries that can impact engineering applications across the range of functions nature already leverages hair for. This is also the reason for the nomenclature used in this work, eschewing biological preferences for those of the computer-aided designer, whenever there is a conflict. Lastly, while this paper emphasizes discrete morphotypes, the reality is that there are several design features of interest even for a given morphotype, much like the bee’s honeycomb has many more features of interest beyond the well-known hexagon, most of which have specific functional benefits [26].

Here, we use microscopy to characterize the diversity of leg hairs in A. mellifera, identifying nine distinct morphotypes and mapping their distribution across leg segments in workers, drones, and queens. With these aims and scope in mind, this work seeks to answer three questions:

- What are the different kinds of hair morphologies that exist on the legs of *Apis mellifera*?
- How are these morphotypes spatially distributed across the legs?
- How do these morphotypes and their distributions vary across leg segments and castes?

By documenting this morphological diversity, we aim to establish a foundation for future studies of hair function and the development of bio-inspired materials.

## 2. Methods

### 2.1 Specimen Collection and Preparation

Adult worker, queen and drone honey bees (*Apis mellifera ligustica*) were used across all aspects of this work. All specimens were obtained post-mortem from the Arizona State University Bee Lab Annex (Mesa, AZ, USA) following mortality due to acute cold exposure (−20 °C). Immediately after collection, bees were stored at 4 °C in sealed containers to minimize tissue degradation. Prior to further study, the forelegs, midlegs, and hindlegs of the bees were excised at the coxotrochanteral joint from the specimens. These were then carefully cleaned using a process developed with the goal of removing organic residue inherent to foraging bees to isolate the role of the hair structures in particle trapping without the influence of this residue. After a study of the efficacy of different approaches, a six-step cleaning process was developed (Supplementary Figure S1a), which uses successive brushes with 200-proof ethanol and an ultrasonic clean in deionized water to remove all organic residue without any signs of visual damage to the hair or underlying cuticle. After cleaning, the legs were inspected with an optical digital microscope (Keyence VHX-X1) to confirm all residue had been removed (Supplementary Figures S1b-c).

### 2.2 Imaging and Mapping

Excised legs were mounted on aluminum stubs (12.5 mm diameter) using conductive carbon tape, oriented to expose both medial and lateral aspects of the forelegs, midlegs, and hindlegs. A Keyence VHX-X1 digital microscope was used to image intact legs mounted on an adhesive stub at magnifications ranging from 50X to 500X. The images acquired provided an initial assessment of hair distribution. Next, the samples were gently dried with compressed air, before proceeding to scanning electron microscopy (SEM) for hair identification and classification. Prior to imaging the hair with the SEM, the samples were sputter-coated with a 10 nm platinum layer using a LUXOR PT Coater (GBC Scientific) in an argon atmosphere to ensure surface conductivity and minimize charging artifacts. The coated specimens were imaged using a Phenom Pharos G2 field-emission gun SEM (from Thermo Fisher Scientific), with a nominal resolution of 2.0 nm at 15 kV. Systematic imaging was performed across all leg segments (coxa, trochanter, femur, tibia, tarsus). The maximum magnification used was 1000X, which was found to be sufficient to identify distinguishing features associated with the different types of observed hair morphologies. An image library was created with over 1000 high-resolution micrographs generated using this process across all castes and are available as Supplementary Materials.

SEM micrographs were then imported into ImageJ [27] and were processed to reduce background noise while preserving edge definition of the hairs. Based on individual hair traits, each was categorized into morphotypes. In parallel, the SEM Library was utilized to support feature identification and classification consistency. Vector-based maps of hair type distribution were generated using Inkscape V1.3 [28], including standardized symbols and color-coded annotations for each hair type. The position of each hair relative to fixed anatomical landmarks was recorded. The final output consisted of contour maps for each segment and leg, with different colors in the contours corresponding to different morphotypes.

## 3. Identification and Classification of Hair Morphotypes

As mentioned before, prior work in *A. mellifera* identified three distinct morphotypes: slender, plumose (or branched), and triangular-tip hair [13]. A prior study of hair in bumblebees identified and proposed sub-types of branching hair: spinulate, plumose, pectinate, fanlike and dendritic [10]. A more thorough classification was developed and proposed for the Peruvian stingless bee [29]. While these are just three of many publications investigating hair in bees, there is no consensus on terminology or classification associated with hair morphotypes.

This work seeks to propose a classification specific to *A. mellifera* that builds on previously developed classification systems described above Imaging the hair on the legs of *A. mellifera* revealed a total of nine distinct morphotypes that can be classified into three different levels, as shown in Figure 3, as (i) slender, (ii) branched, and (iii) specialized. Slender and branched hair dominate most of the area coverage, while specialized hair defy this dual-classification and as will be shown later, are highly localized to specific leg segments and castes. In this section, each of these main types, and the sub-types within them are demonstrated, with justifications given for their nomenclature and classification, along with a discussion of their distinctive geometric features, following an emphasis on shape and distribution proposed first for cellular materials [30]. Formal definitions of each hair morphotype are provided in Appendix A. A table enabling comparison for each design feature across all nine morphotypes is provided in Appendix B.

**Figure 3.**
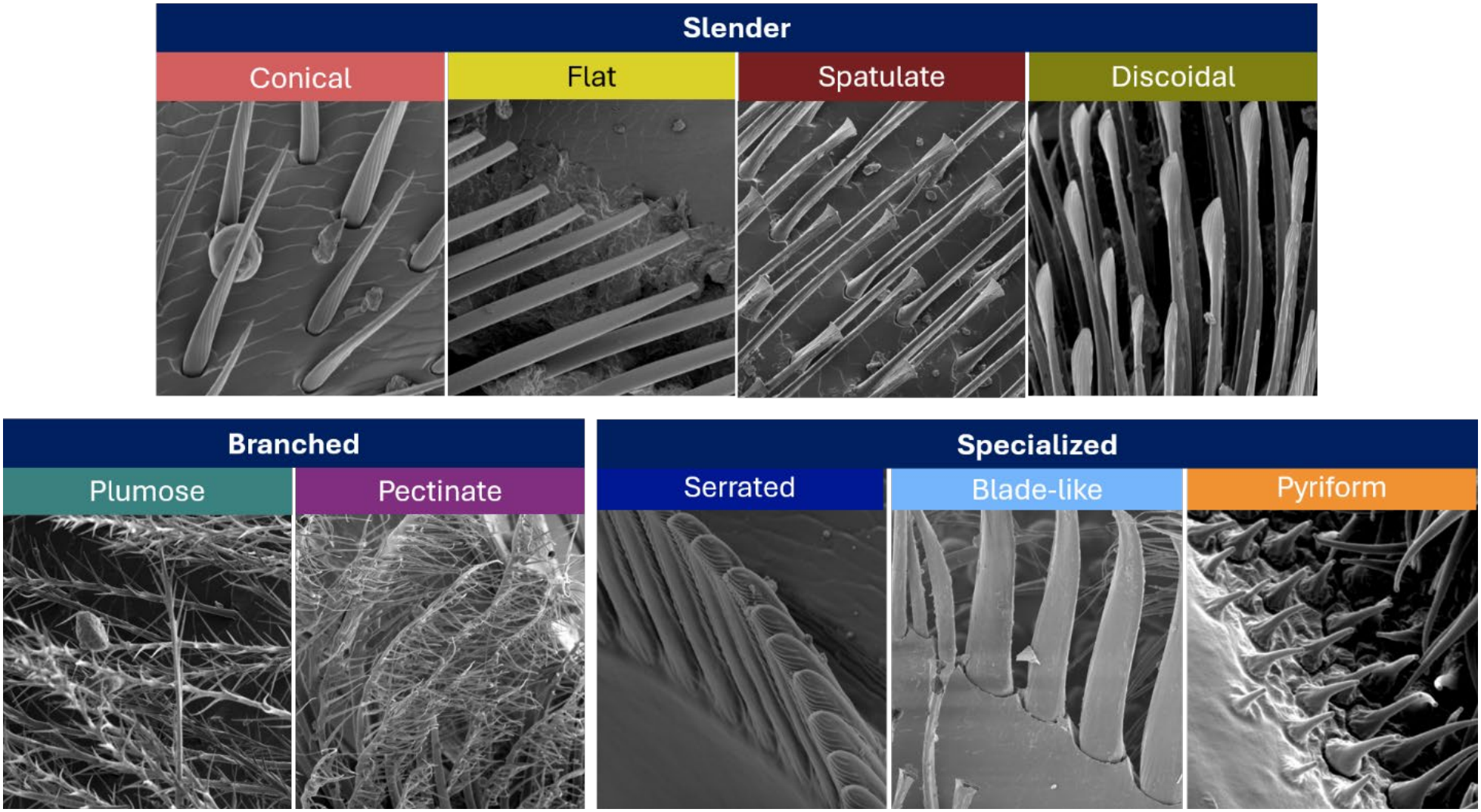
A design-oriented classification, as proposed in this work, consisting of three main hair types: slender, branched and specialized.

### 3.1 Slender Hairs

Slender hair are the most commonly observed and described morphotype in insect species in the literature. In this work, we propose that the term “slender” be used to describe the overall shape of the hair, having a narrow cross-section and long length (i.e. high length to width aspect ratio) – and that they further be classified into sub-types depending on the shape of the distal, or terminal end, following an approach used in the study of hair-like materials on the feet of beetles [31]. This work, studying the hair of *Apis mellifera*, found four of these sub-types, described below.

#### 3.1.1 Conical hairs

Conical slender hairs are distinguished by their cone-shaped, pointed ends. These are likely the most common conception of what hairs look like – long, slender and ending in a pointed tip. And yet, as shown in Figures 4a-4e, even for this relatively simple, commonly conceived hair, there are several design features that are worthy of study. This work does not seek to associate these features with functional benefit but identifies them for such study in the future. The following design features are worth remarking upon:

- Length: Conical hairs have the largest spread in hair length across all morphotypes, ranging from hundreds of microns (Figure 4a, 4c) to tens of microns (Figure 4d).
- Cross-section: While difficult to establish definitively, conical hairs appear in the images to have circular cross-sections (Figures 4a, 4d).
- Curvature: Conical hairs can also be straight (Figure 4d, 4e) or curved. This curvature could be across the entire hair (Figure 4a) or localized towards the end (Figure 4c). The longer the hair, the more likely it is to be curved.
- Distribution: Conical hairs tend to have a stochastic distribution with no clear alignment, with spacing between hairs increasing with length, giving the impression of similar density (Figures 4a-4e).
- Sockets: While most conical hairs show the presence of sockets that they emerge from (Figure 4b, 4d), this is not always the case and sometimes the hairs seem to emerge directly from the cuticle (Figure 4e).
- Ridges: Not all conical hairs demonstrate ridges (Figure 4a, 4c), but these occur particularly in shorter conical hairs without curvature (Figure 4b and 4e).

**Figure 4.**
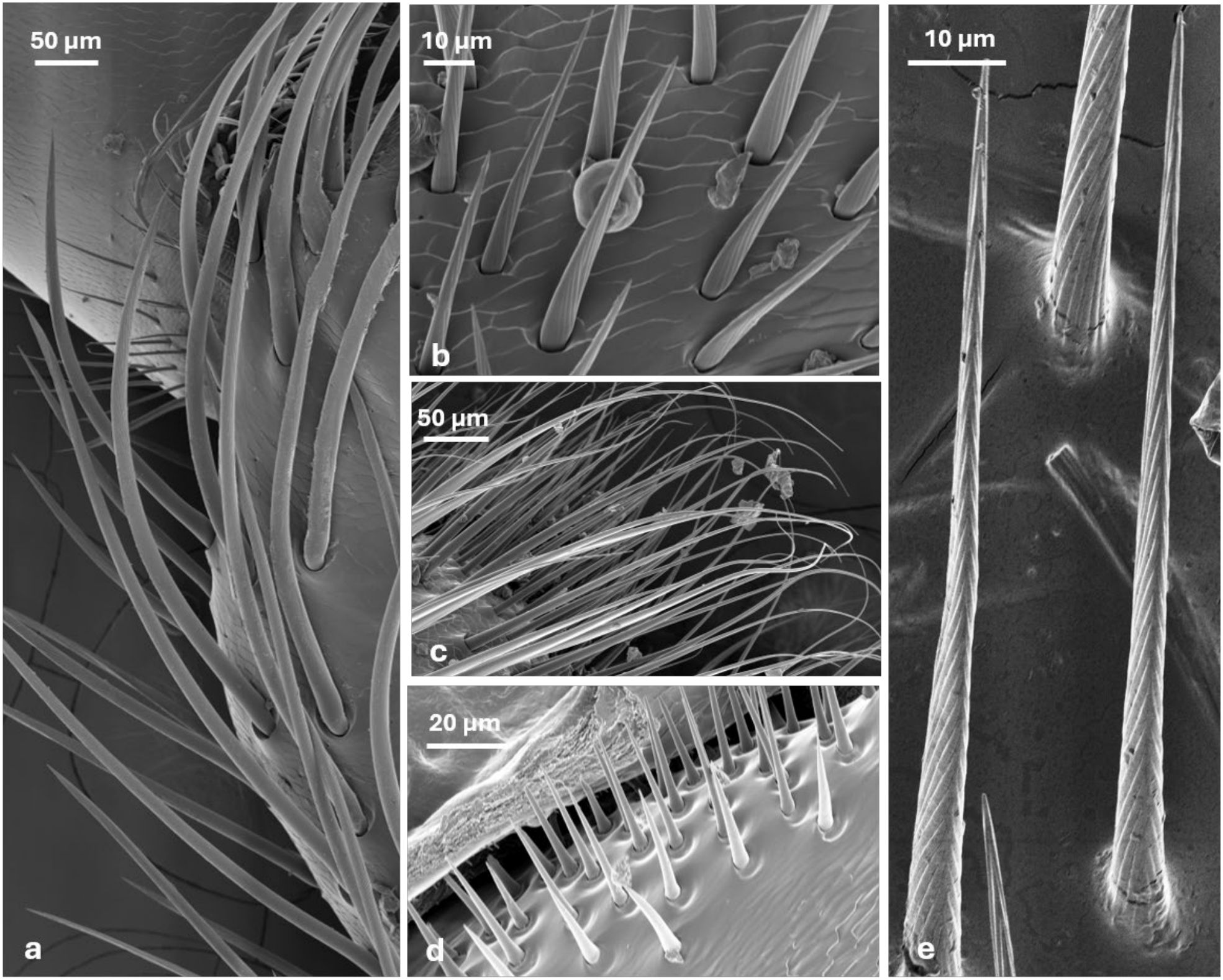
Conical, slender hairs found in the legs of *Apis mellifera* showing variable geometric features: (a) curved conical hairs, (b) short hairs with gentle curvature, (c) long hairs with curved tips, (d) short, straight hairs with clear sockets, and (e) conical hairs without sockets, and possessing ridges.

#### 3.1.2 Flat hairs

Flat, slender hairs are similar to conical hairs with a pronounced reduction in cross-sectional area towards the tip but have a flattened tip instead of a pointy end, as if the tips were chopped off with scissors. As shown in Figures 5a-5f, they tend to lack the morphological diversity seen for conical hairs, but nonetheless possess some features of note:

- Length and Curvature: Flat hairs tend to be several hundred microns in length with slight but evident curvature and exhibit lesser range in length and curvature compared to conical hairs (Figures 5a-f).
- Cross-section: Flat hairs appear to have elliptical cross-sections all the way up to their tip ends (Figures 5b, 5e).
- Distribution: Flat hairs are arranged in distinctive row-wise (Figures 5a-b) or stochastic (Figures 5c-e) distributions.
- Sockets: All flat, slender hairs emerge from sockets.
- Ridges: Ridges occur occasionally in these hairs and tend to be found when the hairs are stochastically distributed (Figures 5c-e) and less so when in row-wise arrangements (Figures 5a-b).

**Figure 5.**
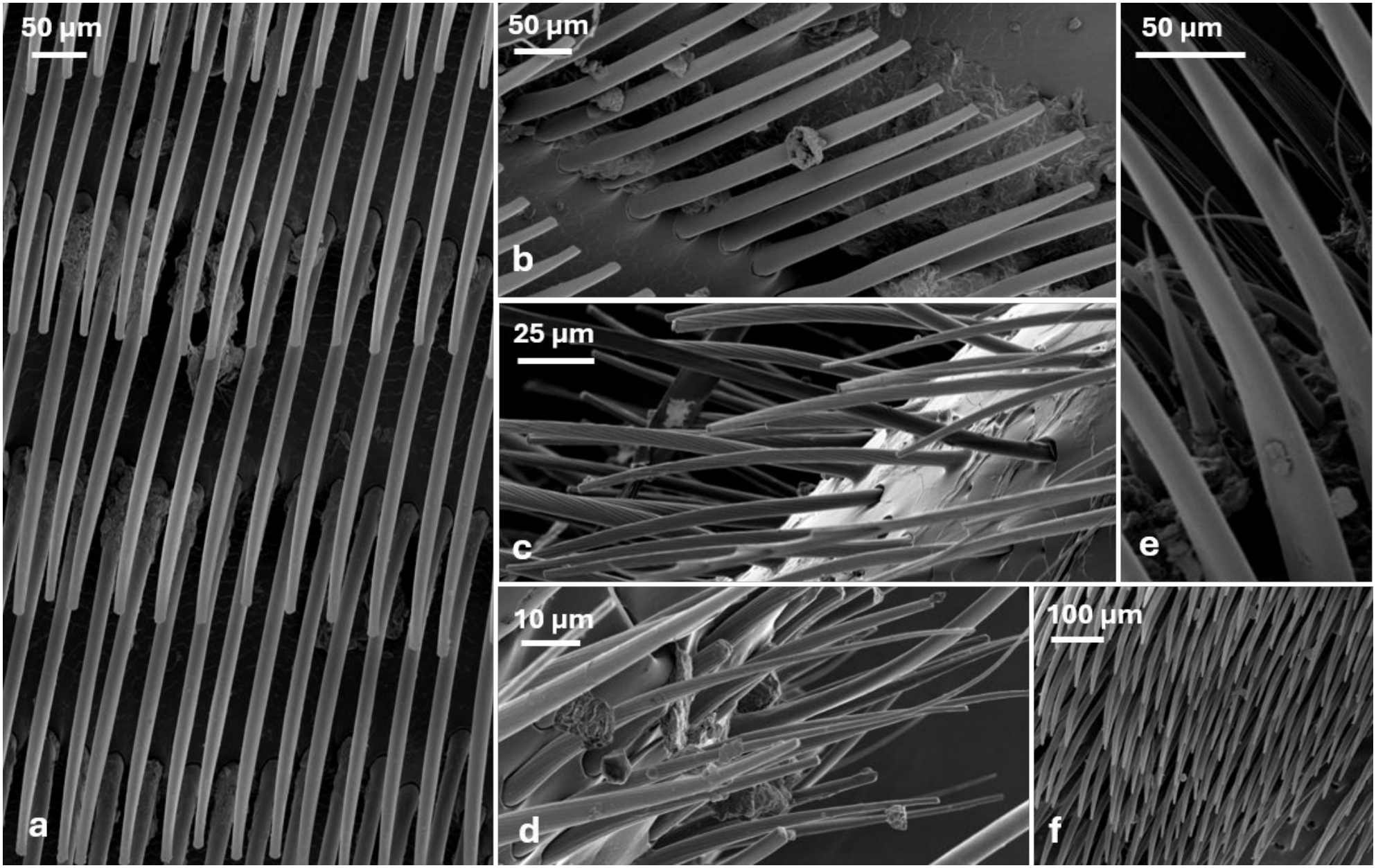
Flat slender hairs have similar shape and size, but show large diversity in arrangement, from (a and b) row-wise distributions, to (c, d, e, and f) more stochastic distributions

#### 3.1.3 Spatulate hairs

Spatulate hairs, also called triangular-tip hairs in the literature, have flattened tips, but unlike flat or conical hairs, there is a very prominent divergence or spreading out of the geometry towards the end, much like a cooking spatula, giving it the name. The hairs themselves tend to have a flatter cross-section in comparison to the circular cross-section evident for conical hair and show lesser diversity within their type as compared to conical and flat hairs. Nonetheless, they have interesting features distinct from the previous two types:

- Length: Spatulate hairs have a fairly consistent length range between 100 and 200 µm (Figure 6a).
- Cross-section: Spatulate hairs have a crescent-shaped section similar to the ribs of celery (Figure 6e).
- Curvature: Spatulate hairs have a uniform curvature across the hair, which bends all hair towards the body (Figure 6b).
- Distribution: One of the most remarkable aspects of spatulate hairs is their consistent triangular tessellation and aligned orientation of the long edge of the spatulate tips along the tessellation lines (Figure 6e).
- Sockets: All spatulate hairs seem to emerge clearly from sockets (Figure 6c).
- Ridges: Of all the slender hairs, spatulate hairs have the most evident and consistent ridge patterns (Figure 6f). They run across the length of the hairs and fan outwards in the spatulate tip (Figure 6c).

**Figure 6.**
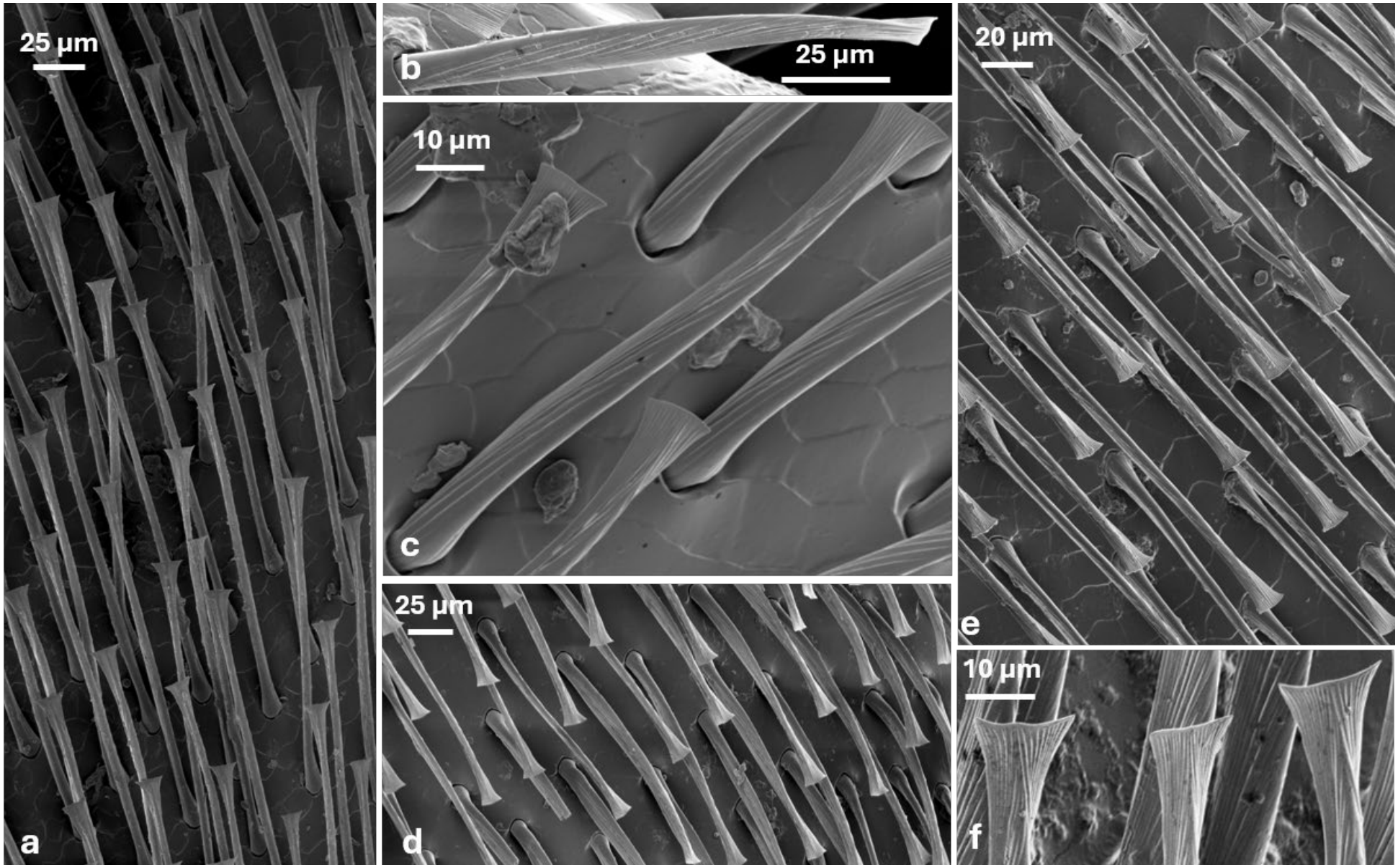
Spatulate hairs have visibly spread-out, spatula-like ends and tend to be (a) a few hundred microns in length, with (b) a flattened cross-section, with (c) evident sockets, and (d) curvature that bends the hair towards the cuticle. The hairs have (e) a near-triangular tessellation, and (f) have very clear ridging throughout the structure with a fan-out structure in the spatulate tip.

#### 3.1.4 Discoidal hairs

The last type of slender hairs observed are the discoidal hairs, which at first glance appear like spatulate hairs and share several properties with them, but have a few clear distinctive elements that make them worthy of being part of a separate sub-type. Most distinctive of these is the leaf- or disc-like shape of the tips (Figures 7a-e), which instead of fanning out like spatulate hair tips do, first spreads out and then back in, much like the shape of a prototypical leaf or the expanded hood-like shape of the head of the cobra snake in its striking posture. Discoidal hairs can be described in the context of the features discussed thus far as below.

- Length: Discoidal hairs, much like spatulate hairs, typically have lengths between 100-200 µm (Figure 7a).
- Cross-section: While difficult to ascertain from the SEM images, the discoidal hair section appears to have a flattened elliptical shape (Figures 7a-b).
- Curvature: Discoidal hairs are quite straight as they emerge fairly normal to the body, with curvature localized towards the tips (Figure 7c).
- Distribution: Like spatulate hairs, the distribution of discoidal hairs approaches a triangular tessellation (Figure 7a).
- Sockets: Discoidal hairs, like most slender hair, emerge from sockets (Figure 7a).
- Ridges: Ridges, like in spatulate hairs, are very evident for discoidal hairs and run from the base all the way to the tip (Figure 7d).

**Figure 7.**
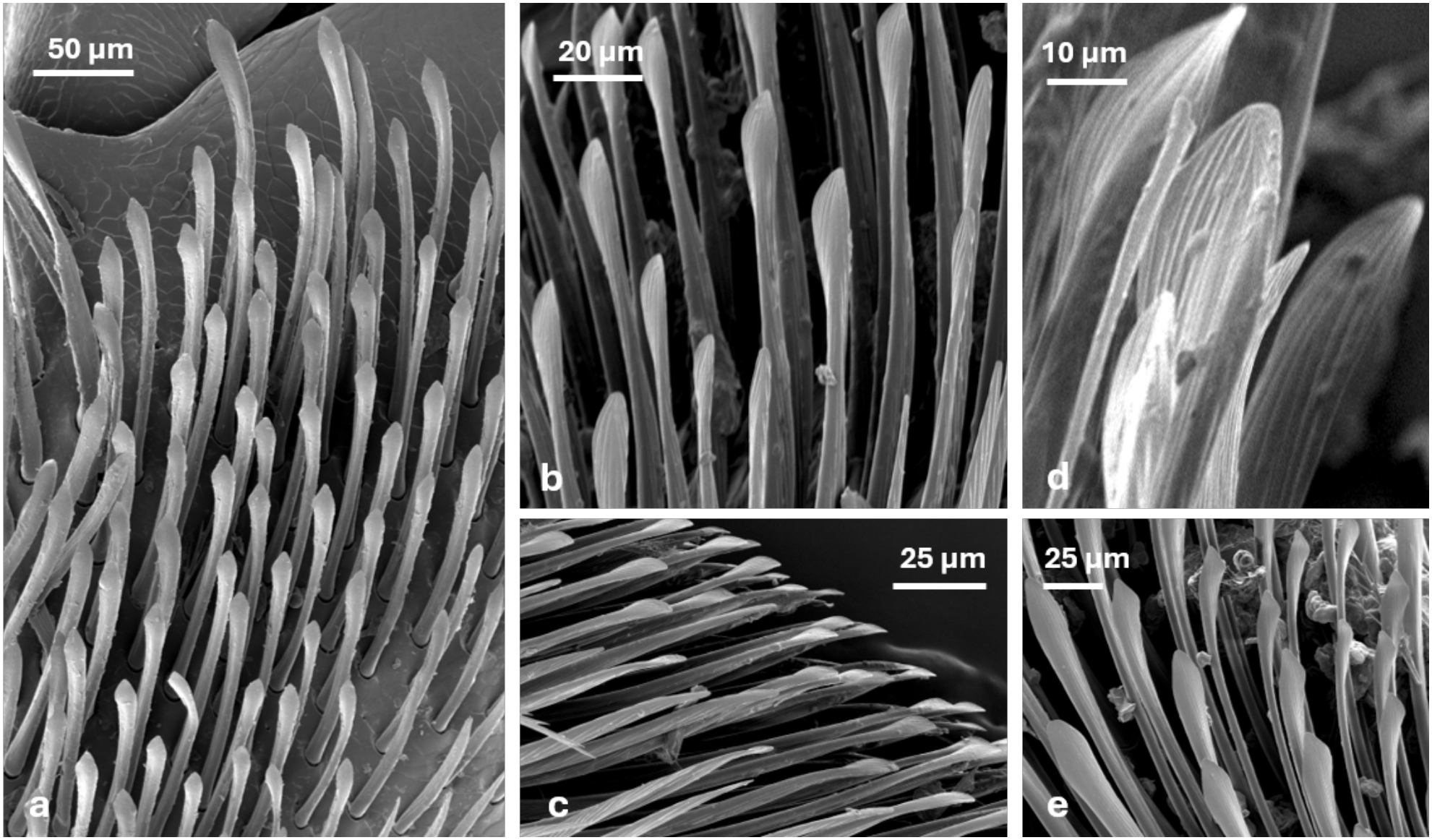
Discoidal hairs are (a) typically 100-200 µm in length with triangular tessellations, (b) have a ladle-like shape at the end of the tip, (c) with ridges running along the length, and (d and e) running to the tip, which have the appearance of a leaf.

### 3.2 Branched Hairs

Branched hairs are prevalent on the body of the *A. mellifera*. As with slender hairs, on closer inspection branched hairs reveal two sub-types: plumose and pectinate.

#### 3.2.1 Plumose hairs

Plumose branching implies feather-like branching – specifically with branches emerging in two or more directions from a central shaft. While bird feathers tend to have branches contained in an approximate 2D-plane, the word plumose in the entomological literature is used more generally for branches emerging in 3D with no preference for a clear direction and this is the approach used here as well, since this is what is typically observed for *A. mellifera* (Figures 8a-h). The following design features of interest were observed for plumose hairs:

- Length: Plumose hairs tend to have some of the longest lengths of all hairs on the legs, even approaching 1 mm in some instances (Figure 8e), though hairs on the order of 0.1 mm are also found (Figure 8a).
- Cross-section: The central shaft of plumose hairs appears to have a circular section (Figure 8b).
- Curvature: Short plumose hairs tend to emerge normal to the body (Figures 8a and 8g), but as the hairs get longer, they tend to have orientations in different directions (Figure 8e).
- Distribution: Plumose hairs have a stochastic distribution (Figure 8e).
- Sockets: These hairs emerge from sockets (Figures 8a, 8e and 8h).
- Ridges: Plumose hairs tend to show no evidence of ridging (Figure 8b).
- Branching pattern: Plumose hairs show no preference in branching for a certain direction (a defining characteristic for this work) and branches tend to emerge at steep angles for short hairs (Figures 8a-b, 8f-h), and become flatter for longer hairs (8c-e), relative to the horizontal.

**Figure 8.**
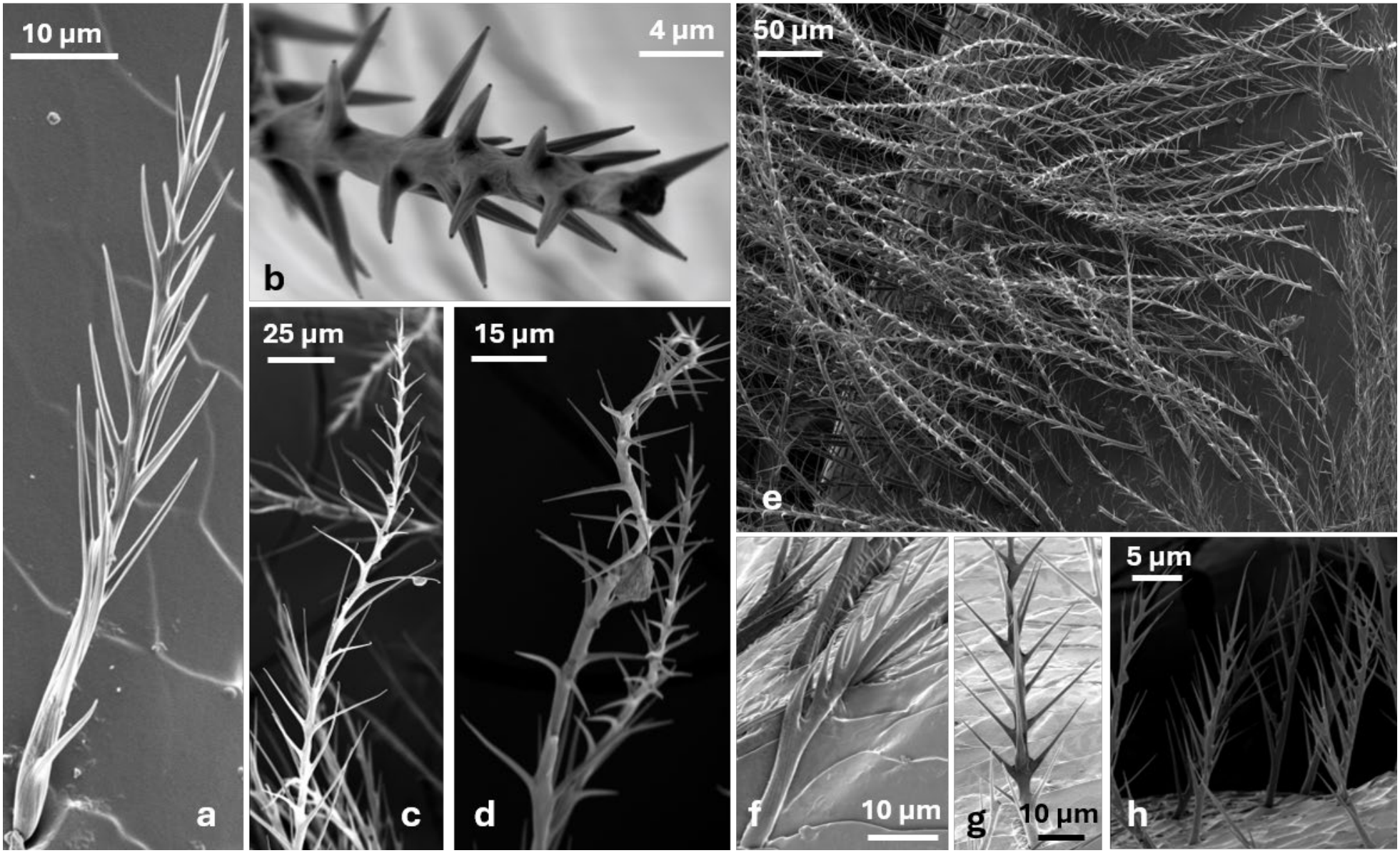
Plumose hairs can be (a) short, on the order of 0.1 mm, or (e) long on the order of 1mm, (b) show no ridges, and have branches emerging at (a, f, g, h) steep angles for shorter hair, and (c, d, e) shallow angles for longer hair

Thus, for plumose hairs, length seems to influence branching behavior, while other properties tend to remain constant across this type.

#### 3.2.2 Pectinate hairs

Pectinate hairs are distinguished from plumose hair in this work by the tendency of their branches to emerge from a central shaft in a preferred direction (Figures 9a-d). Unlike branched hairs, as will be shown later, these hairs are only found on the hind legs of the drone bee, and were first reported in 1975 [32]. While in principle this makes these hairs highly specialized, their clear branching structure sets them apart from the hair morphotypes to follow. Pectinate hairs have the following features of interest:

- Length: Pectinate hairs are approximately 0.1 mm in length, with little variation noticed in the images studied (Figures 9a-b).
- Cross-section: Images suggest a circular cross-section of the central shaft and the emergent branches (Figures 9b-c).
- Curvature: All pectinate hairs have uniform and consistent curvature that follows the direction of the branches (Figures 9b-d).
- Distribution: Pectinate hairs seem to track to a square grid-like tessellation (Figures 9a-b).
- Sockets: Images suggest pectinate hairs do not emerge from sockets (Figures 9b-c).
- Ridges: As with the plumose hairs, no ridges are observed for pectinate hairs.
- Branching pattern: Unlike plumose hairs, pectinate hairs show a clear preference for branching direction (Figures 9a-d).

**Figure 9.**
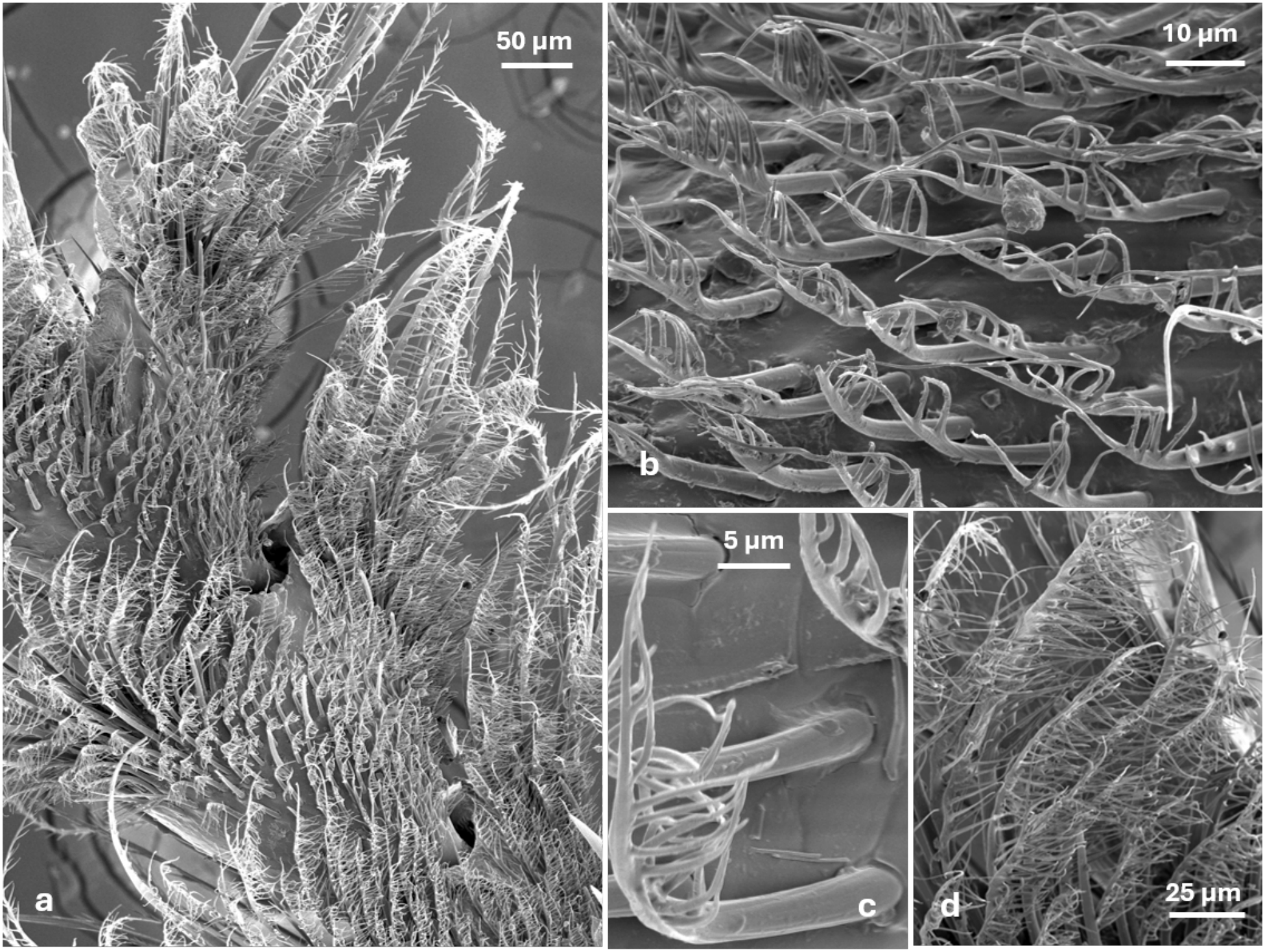
Pectinate hairs, found exclusively on the hind legs of the drone (a) are found in dense clusters with variable curvature and lengths on the order of 0.1 mm, (b) with near triangular tessellation, showing (c) branches emerging at shallow angles along one dominant direction, and (d) these directions collectively pointing in the direction of the curvature.

### 3.3 Specialized hairs

While the previous hair morphotypes were described by their geometry, specialized hairs are a category that are described by their highly localized occurrences, distinct morphologies, and/or association with specialized behaviors (e.g., entennal cleaning). Three specialized hair types were found on the legs of *A. mellifera*: serrated, blade-like, and pyriform.

#### 3.3.1 Serrated hairs

Serrated hairs are only found in the forelegs of the *A. mellifera* and are well-known for their collective comb-like role in antenna cleaning. Recently, their catapult-like stiffness properties have also been exploited to develop bio-inspired cleaning mechanisms [33]. This work, on close examination of the structure of these hairs found that they are not merely curved cylinders, but they also have serrations emerging from their two sides (Figures 10a-e). These serrations are what led this work to propose this name for these hairs. Serrated hairs in the antenna cleaner have the following geometric properties of interest:

**Figure 10.**
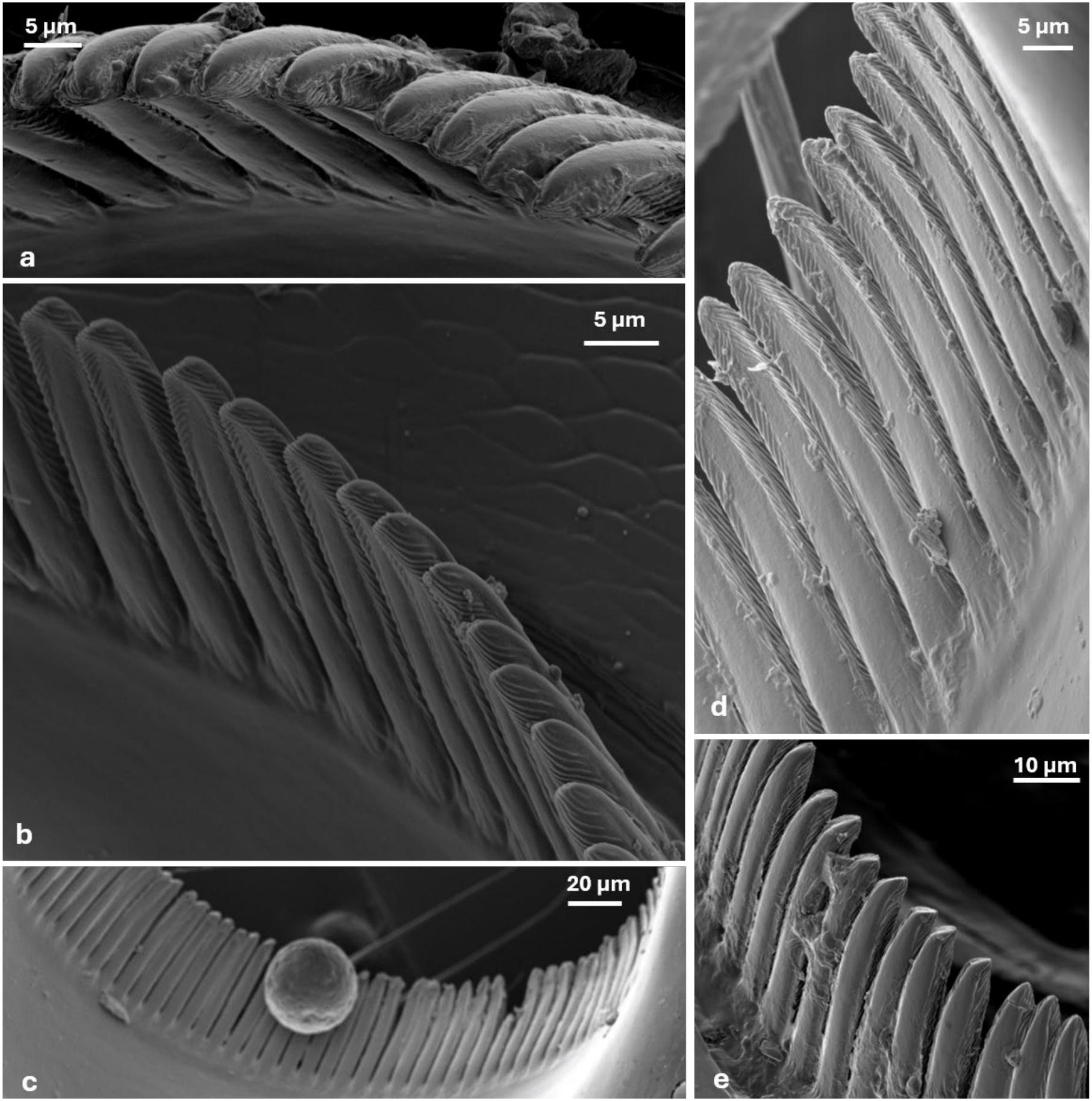
Serrated hairs that constitute the comb of the antenna cleaner with (a) semi-elliptical cross-section, (b) visible serrations on the sides adjacent to the gap between the hairs, (c) which are involved in trapping and removing particles from the antennae, (d) emerge from the base of a comb without any sockets, and (e) have a slight curvature pointing in the same direction.

• Length: Serrated hairs all have a length of approximately 0.1 mm (Figure 10c).

• Cross-section: The cross-section of these hairs approaches a semi-ellipse – flat on one end, with an elliptical shape on the other (Figure 10b).

• Curvature: All serrated hairs have a similar curvature leaning into the same side to form a comb like structure (Figure 10e).

• Distribution: Serrated hairs are well distributed around a circular comb in an equidistant manner (Figure 10c).

• Sockets: No sockets are seen for these hairs – they emerge directly from the underlying structure (Figure 10d).

• Ridges: Ridges are the defining feature of this hair type – they occur adjacent to the gaps between the hairs (Figure 10a-b).

#### 3.3.2 Blade-like hairs

Blade-like hairs are only found on the hindleg tibia of the worker bee in *A. mellifera*. These specialized hairs constitute the rastellum, which is part of the pollen-handling apparatus of the worker bee, and as such does not occur on the queen or the drone. These hairs have a distinctive, shark-fin shape (Figures 11a-d) and are used to scrape and press the pollen onto the hindleg for storage. Blade-like hairs have the following geometric features of interest:

**Figure 11.**
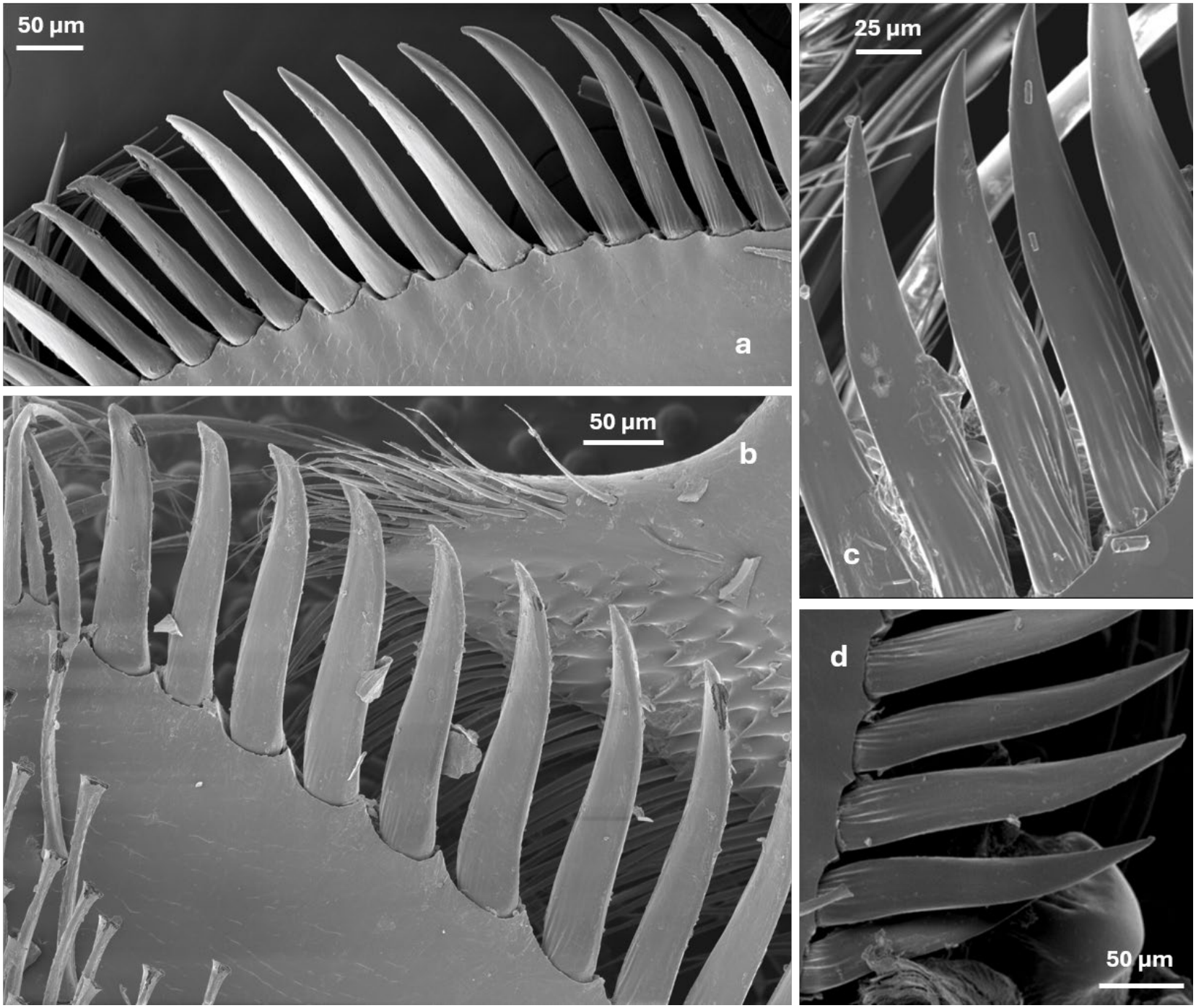
Blade-like hairs are exclusively found in the rastellum of the worker honey bee, and consist of (a) flattened hairs, (b) arranged in a single row with (c) each hair slightly twisted, and (d) emerging from an edge-socket like structure.

• Length: All blade-like hairs have a length of approximately 0.3 mm, and have, unlike other hairs, substantial width as well, of approximately 50 µm (Figure 11a).

• Cross-section: Blade-like hairs have a very flattened form with a thin, rectangular slice-like section similar to the blade of a knife (Figures 11a-d).

• Curvature: Blade-like hairs have a slight, but visible twist (Figure 11a) but project vertically at the edge of the tibia without prominent bending curvature.

• Distribution: These hairs are all arranged in a row, much like serrated hairs discussed previously (Figures 11a-b).

• Sockets: SEM images suggest a socket-like base from which these hairs emerge (Figure 11a), but since these are at the edge, it is difficult to ascertain this with confidence.

• Ridges: No ridges are observed on these hairs.

#### 3.3.3 Pyriform hairs

The hair morphotype observed on the legs of the *A. mellifera* is the pyriform, or pear-like, hairs which are found exclusively in the joint regions for all three castes, as will be shown later. These hairs are distinguished by their very short length (under 5 µm), which is possibly why they are not as commonly described in comparison to the previously discussed hairs. Similar hairs have been reported in a stick insect [34] and also shown in an SEM image in a report for *A. mellifera* [35]. These hairs have a very distinctive structure, with a bulbous, pear-like base and a conical tip (Figures 12a-e), which inspires their name selected here, which has been previously used to describe similar structures in plant trichomes [36] and spider hairs [37]. Other geometric features of interest are:

**Figure 12.**
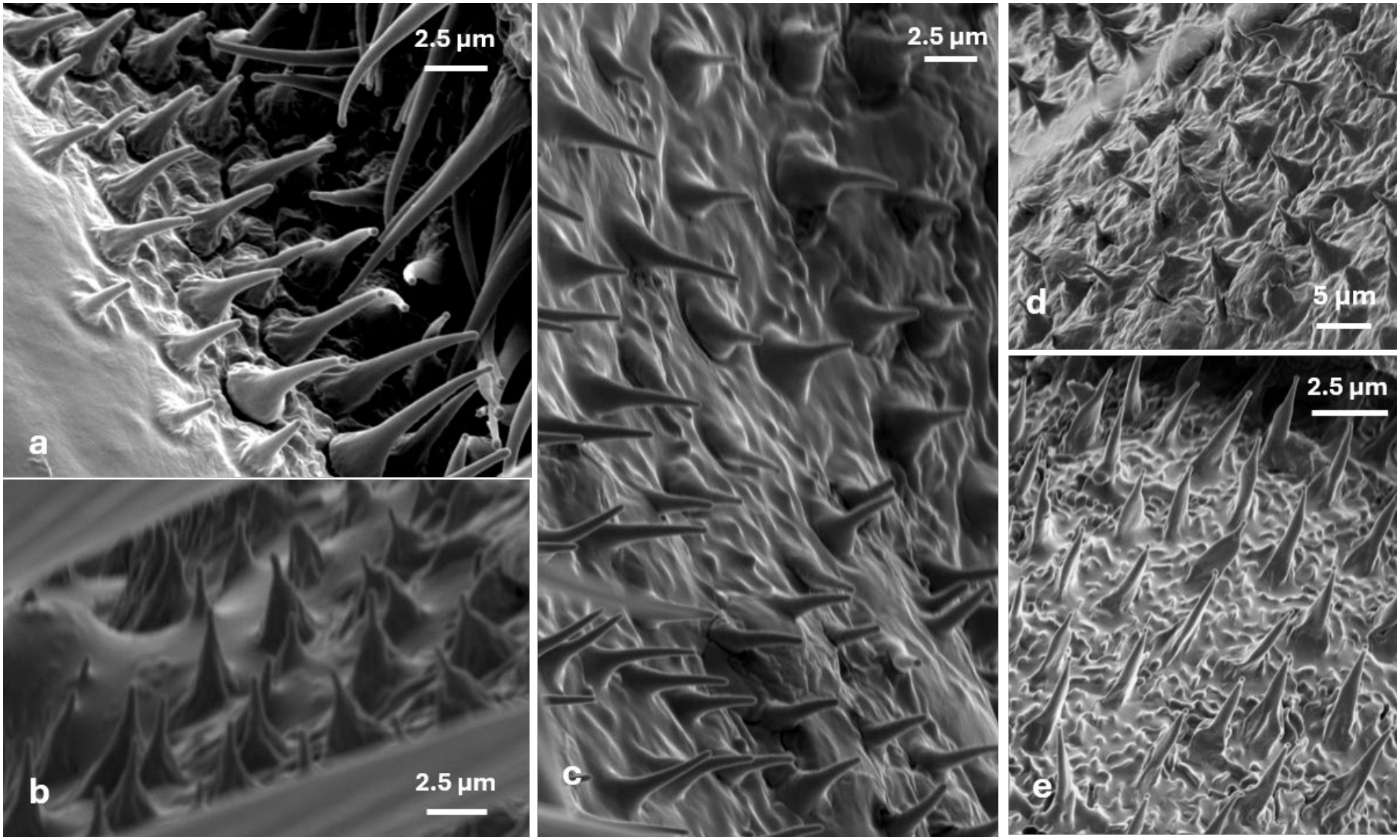
Pyriform hairs are exclusively found near leg segments, and (a) characterized by their short length (under 5 µm), and (b) pear-like structure, occurring in (c-e) stochastic distributions.

• Length: As mentioned above, pyriform hairs have lengths under 5 µm and are the shortest hairs found on the legs of *Apis mellifera* in this study.

• Cross-section: The cross-section of these hairs is circular, but varies in diameter from the large bottom to the small tip at the top (Figure 12a).

• Curvature: These hairs have no significant curvature and project outwards normal to the body (Figures 12a-e).

• Distribution: The hairs appear to have a stochastic distribution (Figures 12a-e).

• Sockets: While difficult to discern conclusively, it appears that these hairs emerge directly from the body, with no sockets (Figures 12a-e).

• Ridges: No ridges are observed on pyriform hairs.

## 4. Hair Maps

Having identified and classified nine distinct morphotypes, the next step in this work was to map where these hairs are located on the legs of honey bees. The scope of this work examines the medial and lateral sides of each of the three pairs of legs (forelegs, midlegs, and hindlegs) across the three castes (worker, queen, and drone). As shown in Figure 13, each leg is divided into five main regions: coxa, trochanter, femur, tibia and tarsus. The tarsus is further divided into five tarsomeres, with the terminal tarsomere bearing the pretarsus, which includes the tarsal claws and arolium. The pretarsus was excluded from this analysis because its small size made preparation and imaging using scanning electron microscopy (SEM) difficult.).

**Figure 13.**
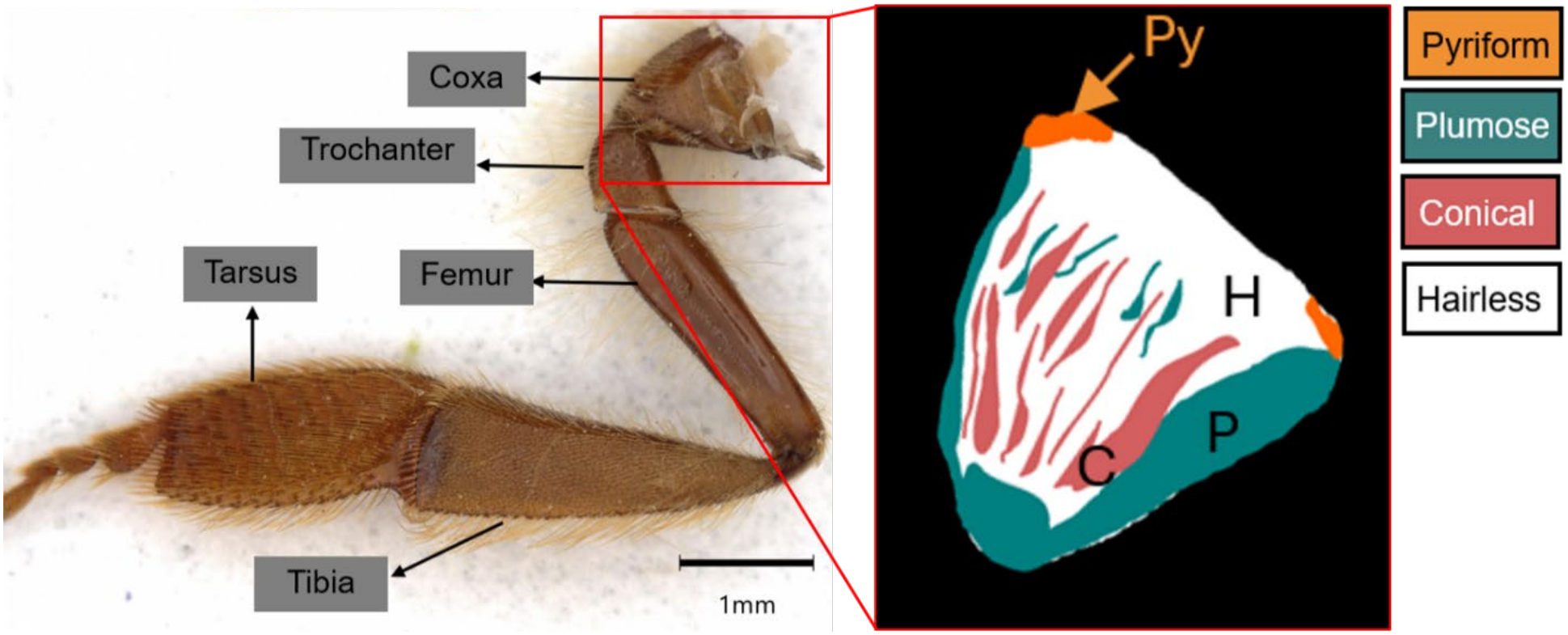
Hindleg of the worker bee showing the different segments, each of which had hair morphotypes identified and mapped as shown in the inset.

The boundaries of each leg segment were used to define an area, which through careful SEM analysis, was populated with the locations where the different hair types were found, as shown in Figure 13 for the coxa. This approach was extended to all segments, legs, and castes for both the lateral (facing away from the body’s midline) and medial (facing toward the body’s midline) surfaces of each leg. The results from this analysis are shown as full field maps of hair morphotype distribution across all castes, in Figures 14a-f, which to the best of the authors’ knowledge, represents the first spatial mapping of hair morphotypes on the legs of *A. mellifera*. These maps were also quantified in terms of the percentage of the total area occupied by a particular morphotype (with the hairless region marked as an additional type), and the graphs corresponding to each of the maps in Figures 14a-f, and the underlying data, can be found in the Supplementary Materials (Figures S2a-f).

**Figure 14.**
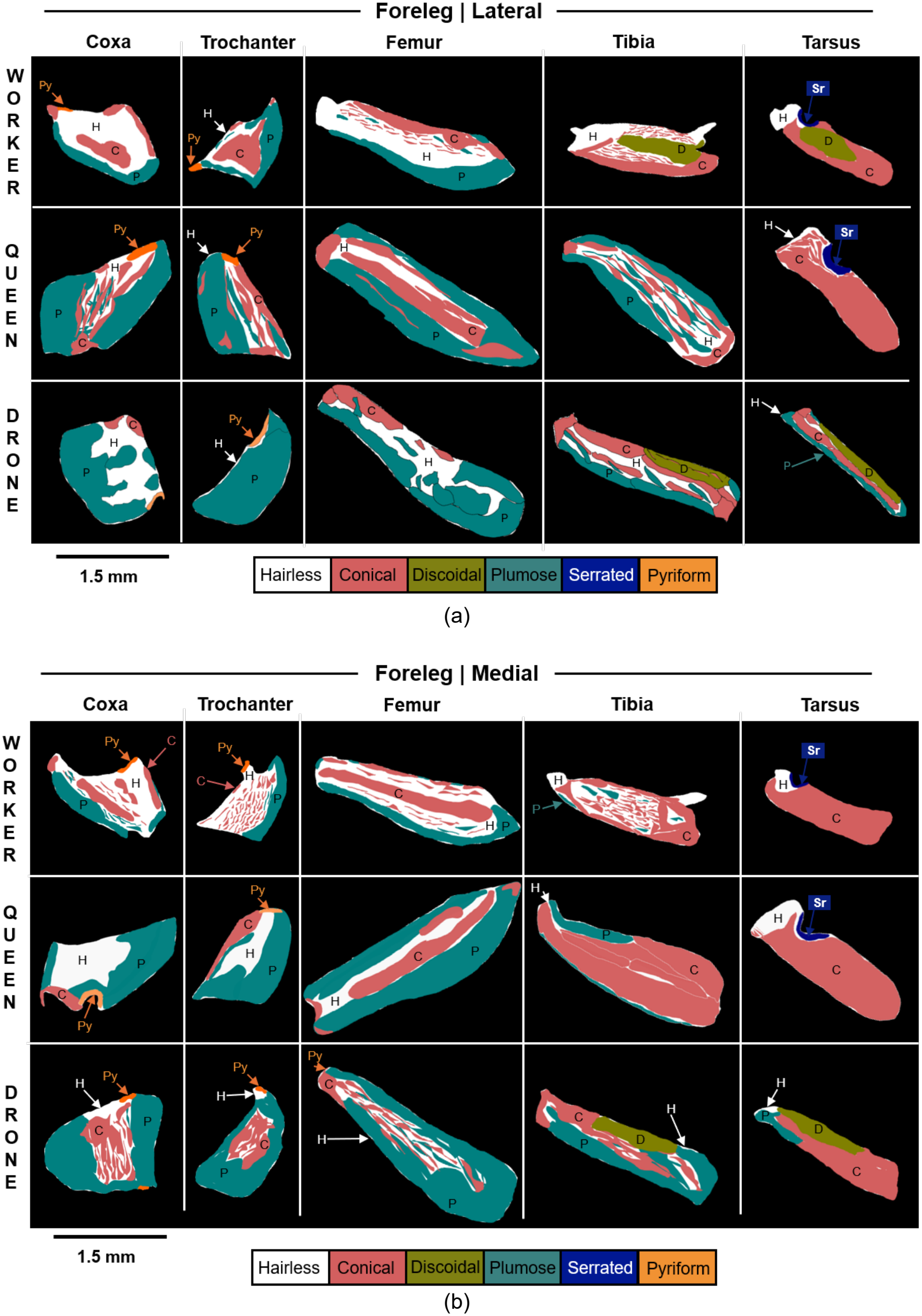
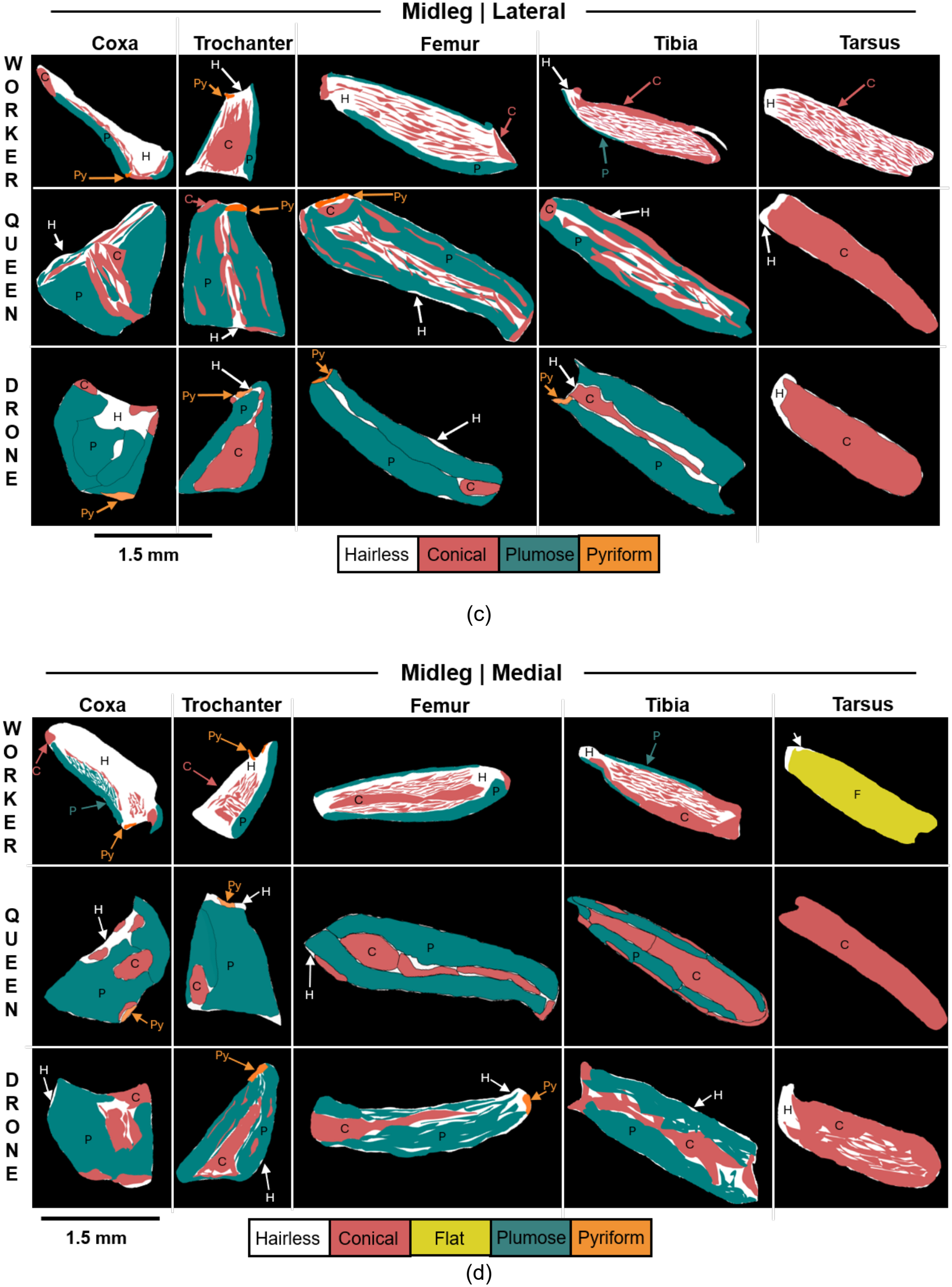
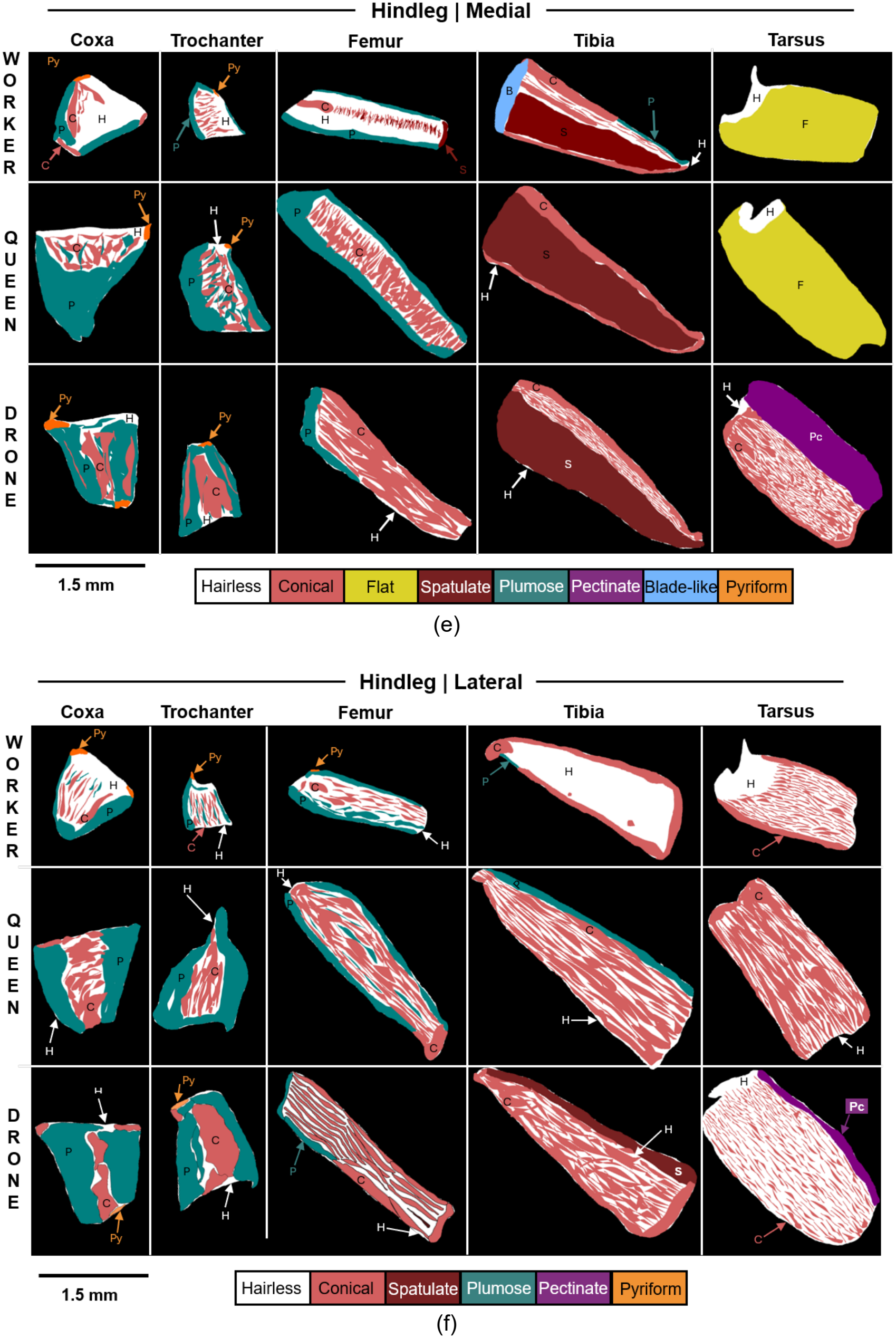
Hair morphotypes mapped onto leg segments for all three castes of *Apis mellifera* for the (a) lateral foreleg, (b) medial foreleg, (c) lateral midleg, (d) medial midleg, (e) lateral hindleg, and (f) medial hindleg –drawn to scale relative to the specimens studied.

## 5. Analysis

The hair morphotype maps enable the estimation of the area covered by a particular morphotype, which is further traceable to specific leg segments and castes. In this section, some of the key threads of interest are pried loose from this data, with the goal of identifying directions for further research.

### 5.1 Total Area Coverage of Hair Morphotypes

The most well-known and studied morphotypes for the hair of *A. mellifera* are the plumose and the slender conical hairs. This is not surprising when one examines the area of the legs that is covered by hair. Figure 15 shows a graph plotting the percentage area covered by a particular hair morphotype for a particular caste. To pick one example to understand how this graph should be interpreted, plumose hairs cover 17% of the area of the worker bee’s legs, with 43% of the area of the legs being hairless. This graph helps uncover some key observations:

**Figure 15.**
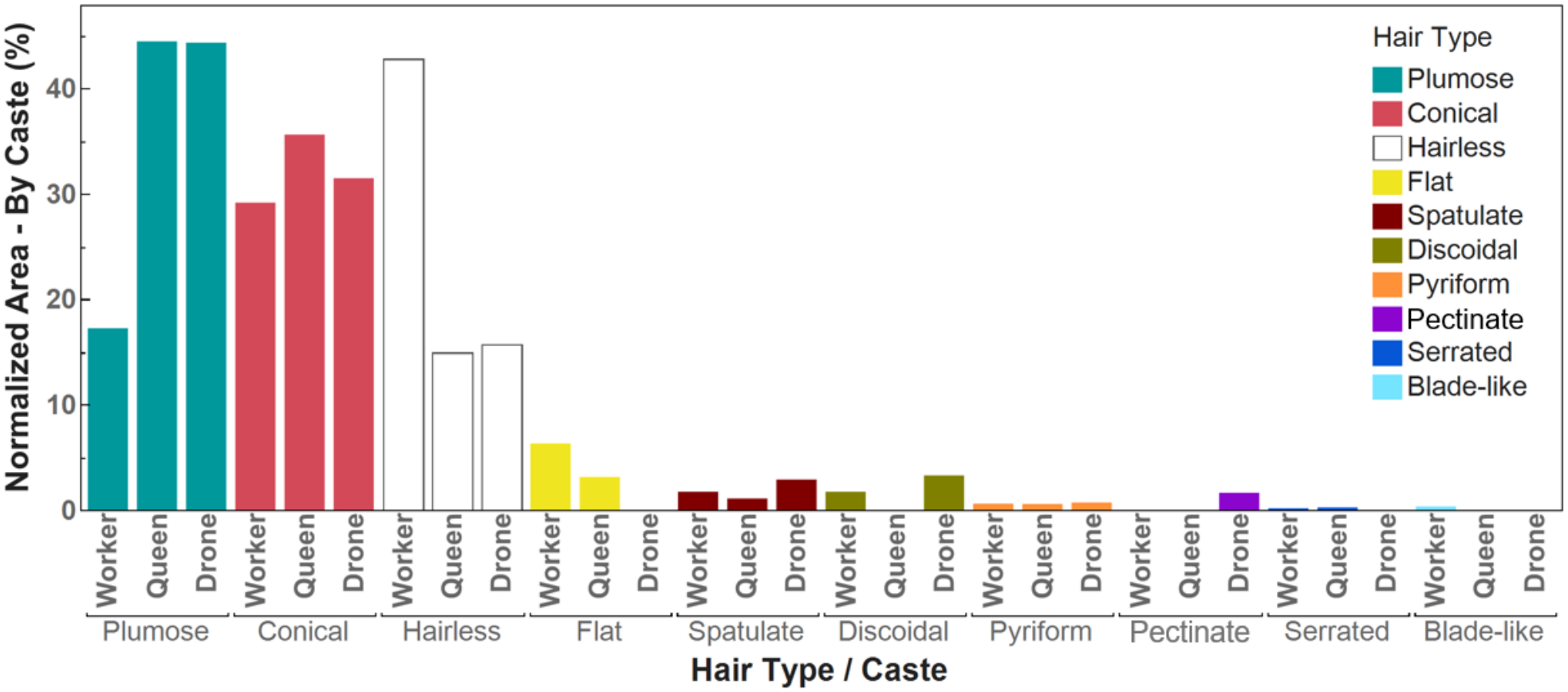
Area coverage by hair type for each caste, normalized by the total area for each caste.

• Plumose and slender conical hairs account for most of the area of the bee’s legs, with the other hair types all occupying less than 10% of the area.

• Remarkably, the worker bee has a significant area (43%) of its legs that is not covered by any hair. This number is much smaller for the queen (16%) and drone (15%), where this area is taken up primarily by plumose hairs, which cover a significantly higher area in these two castes in comparison to the worker bee.

• Slender conical hairs cover similar areas across all three castes, between 29-36%.

• Four of the nine hair morphotypes are found on the legs of all three castes: plumose, conical, spatulate and pyriform. Three morphotypes are only found on two castes: of these, flat and serrated hairs are found on the worker and queen only, while discoidal hairs are only found on the worker and drone. Finally, two morphotypes are only found on one caste: blade-like hairs in the rastellum are unique to the worker bees, and the pectinate hairs are unique to the drone.

### 5.2 Hair Morphotype Distribution Across Leg Segments

In this section, the distribution for all hair morphotypes is examined, with the exception of the serrated hairs (in the antennae cleaner region) and the blade-like hairs (in the rastellum). These two are excluded from further discussion since their location and functions are well known in the literature.

#### 5.2.1 Plumose Hair

A remarkable finding from Figure 15 is that plumose hairs cover a smaller area fraction for worker bees compared to the queen and drone. Worker bees are, of course, involved in several tasks using their legs in ways that is not required of the drone and queen bees, such as collecting, transferring and carrying pollen, manipulating wax scales, building and repairing tasks in the nest, and waggle-dance communication [38]. As shown in Figure 16, the reduction in plumose hair coverage for the worker bee is most obvious for the tibia and the tarsus across all legs – for the hindleg, this is true for all three castes. These two segments are particularly involved in pollen processing and storage, for which it is feasible that plumose hair are less optimal than slender hair and hairless surfaces, and have other functional benefits not associated with pollen management. The higher presence of hairless regions in worker bees (Figure 15) could indicate their importance in pollen collection to ensure sufficient space between hair for capture and removal of pollen (much like spacing between the bristles in a comb or brush is optimized), as well as for storage on the lateral surface of the hindleg tibia, for which a hairless surface ensures easy adhesion and removal of the pollen basket.

**Figure 16.**
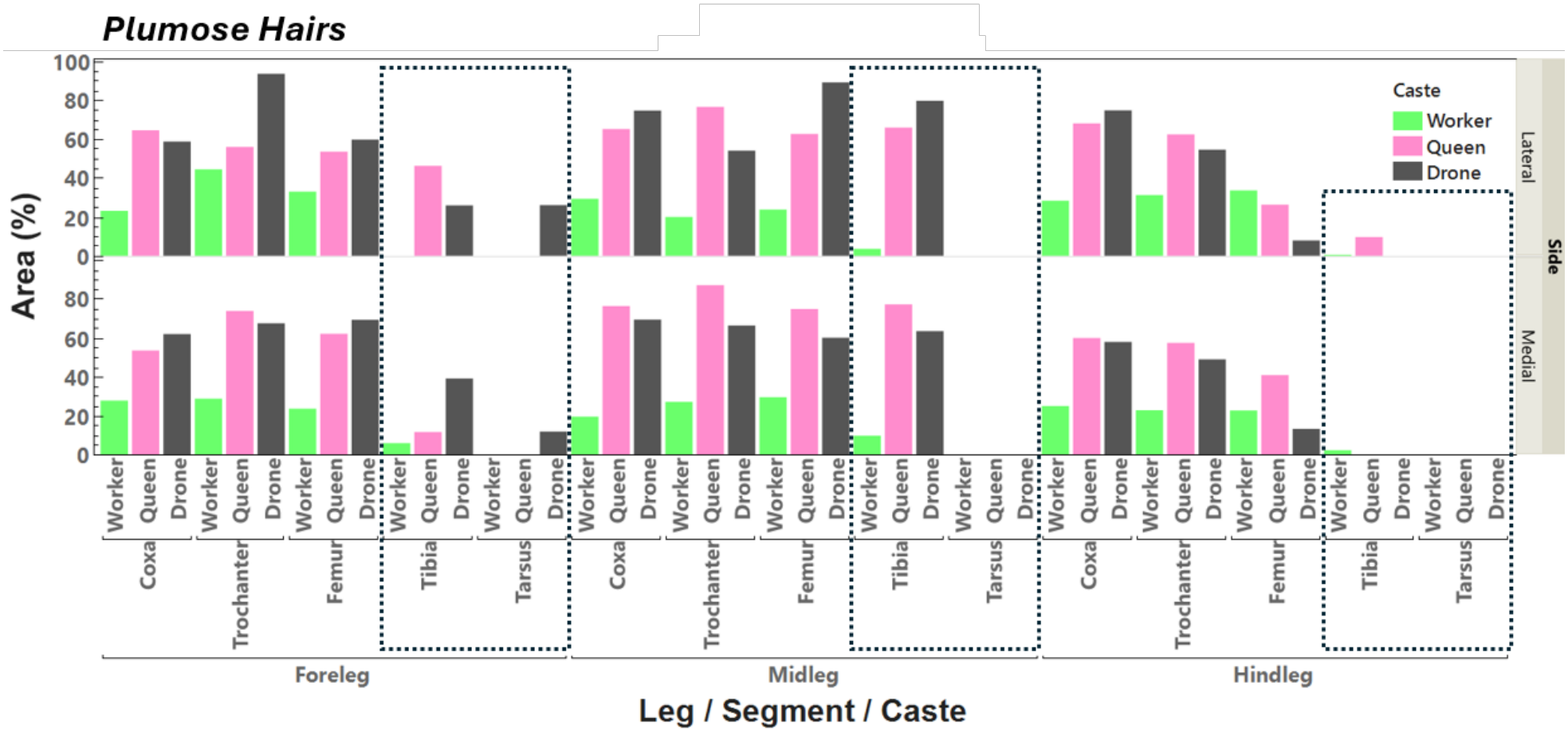
Plumose hair area coverage for each of the three castes (shown with different colors) across all leg segments and legs. While plumose hair is a lower percentage of area coverage for worker bees across all segments, the difference is particularly remarkable for the tibia and tarsus across all legs.

#### 5.2.2 Conical Hairs

Among the most prevalent morphotypes, conical hairs have the most uniform distribution across all leg segments and castes. As shown in Figure 15, in the aggregate, they occupy a similar percentage of the leg area (30-35%) across all castes, but they are also distributed equivalently across all legs and segments within each caste, as shown in Figure 17, where data is aggregated for both medial and lateral sides, separated by leg segments and for three castes (in different colors). This suggests the foundational role of conical hairs in development, and their further modification, either through changes to the tip or by the emergence of branches, for specialized tasks.

**Figure 17.**
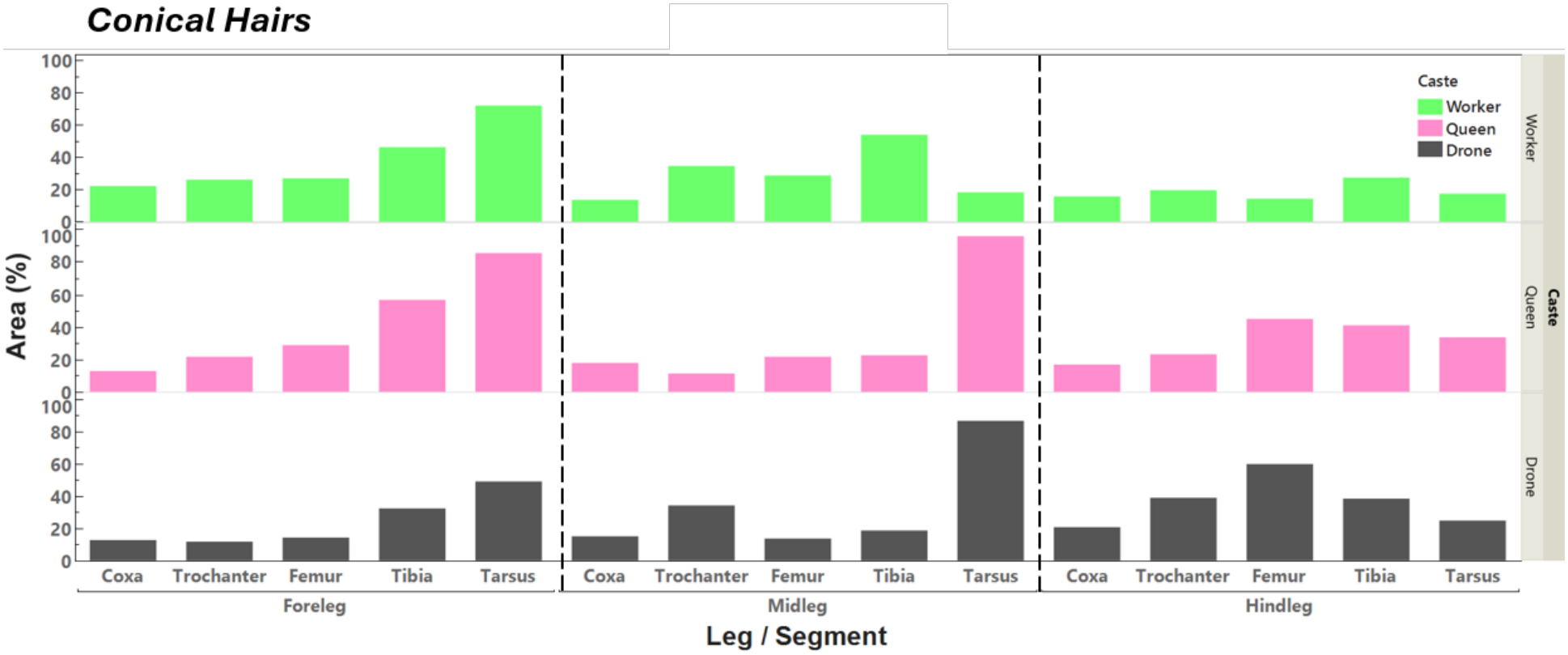
Conical hairs show fairly similar distribution across all legs and segments for all three castes - the only hair type that shows this behavior.

#### 5.2.3 Flat and Pectinate Hairs

Flat hairs are only found on the medial hindleg tarsus of the worker and queen bees (Figures 15 and 18), and on the medial midleg tarsus of the worker. When they are found on these segments and castes, they are the only hair morphotype to appear on that segment, a finding unique to flat hairs. As shown in Figure 18, the medial hindleg tarsus of the drone bee on the other hand is covered with conical hairs and a strip of pectinate hairs – in fact, the pectinate hairs only appear on the hindleg tarsus of the drone bee and do not appear anywhere else across any of the three castes, and this suggests their functional specialization for a task unique to drones. Prior studies have identified the role of the drone’s legs in mounting the queen prior to copulation – while the foreleg and midleg make initial contact, “the metatarsi of the male’s hind legs cling to the ventral side of the queen’s abdomen” [39]. Pectinate hairs on the drone have been implicated in this process by Ruttner [40], who called them “Hafthaare” in German – or adhesive hairs, and proposed that the curved tips of the fine branches substantially increase adhesion.

**Figure 18.**
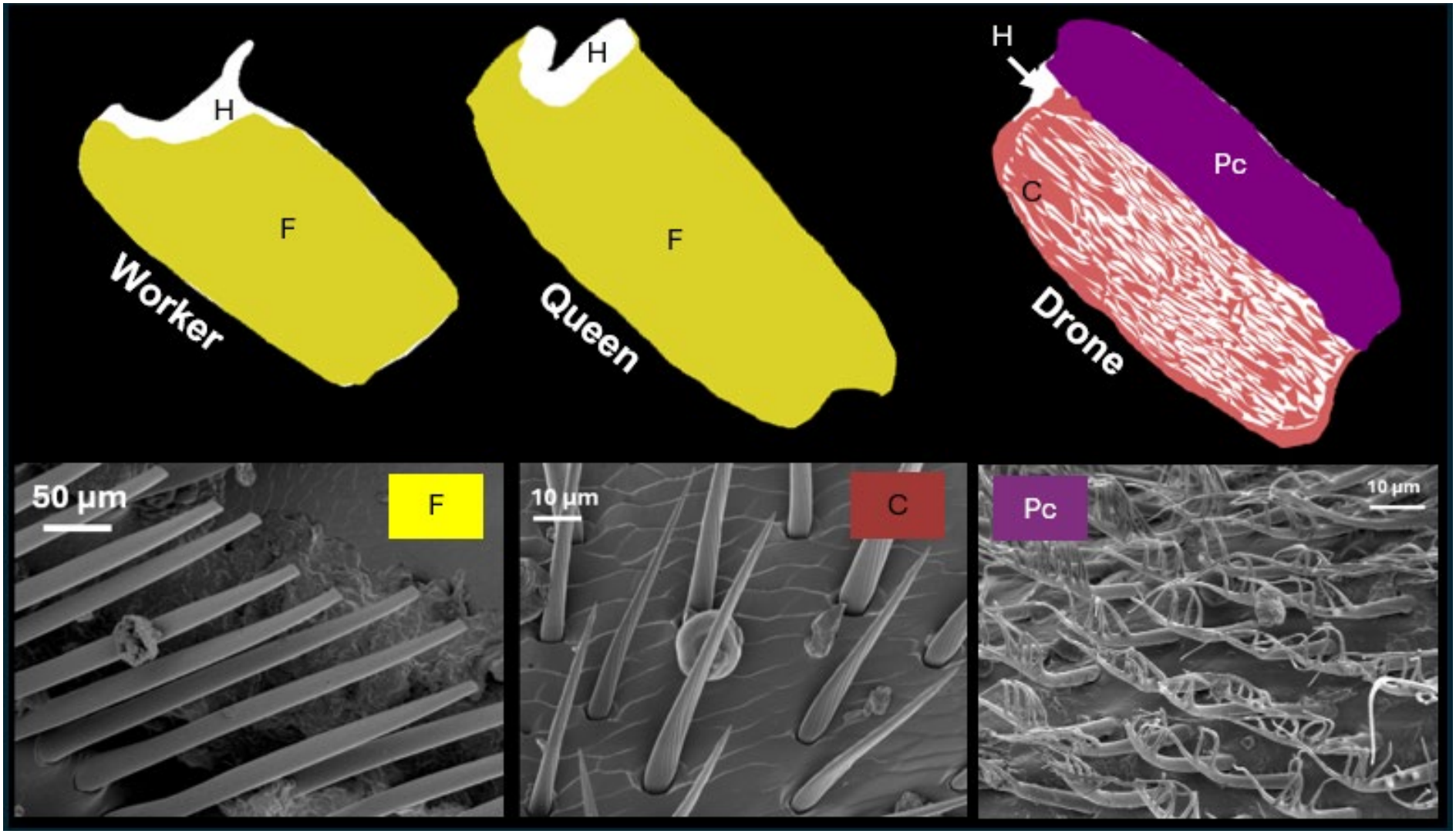
Distribution of hairs on the medial hindleg tarsus for the worker, queen and drone, showing three morphotypes: exclusively flat on the worker and queen, conical and pectinate on the drone.

#### 5.2.4 Discoidal and Spatulate Hairs

Discoidal and spatulate hairs are distal modifications of slender hairs. While they are found on all three castes, they are predominantly on the worker and drone, occurring in the foreleg tibia and tarsus, and the hindleg tibia for these two castes, as shown in Figure 19. Neither hair morphotype is found on the midleg, suggesting a specialization of these hairs for purposes of adhesion to a more complex range of surfaces than the queen bee has to navigate, following similar observations in beetles where such hair morphotypes have been implicated with the function of surface adhesion [31].

**Figure 19.**
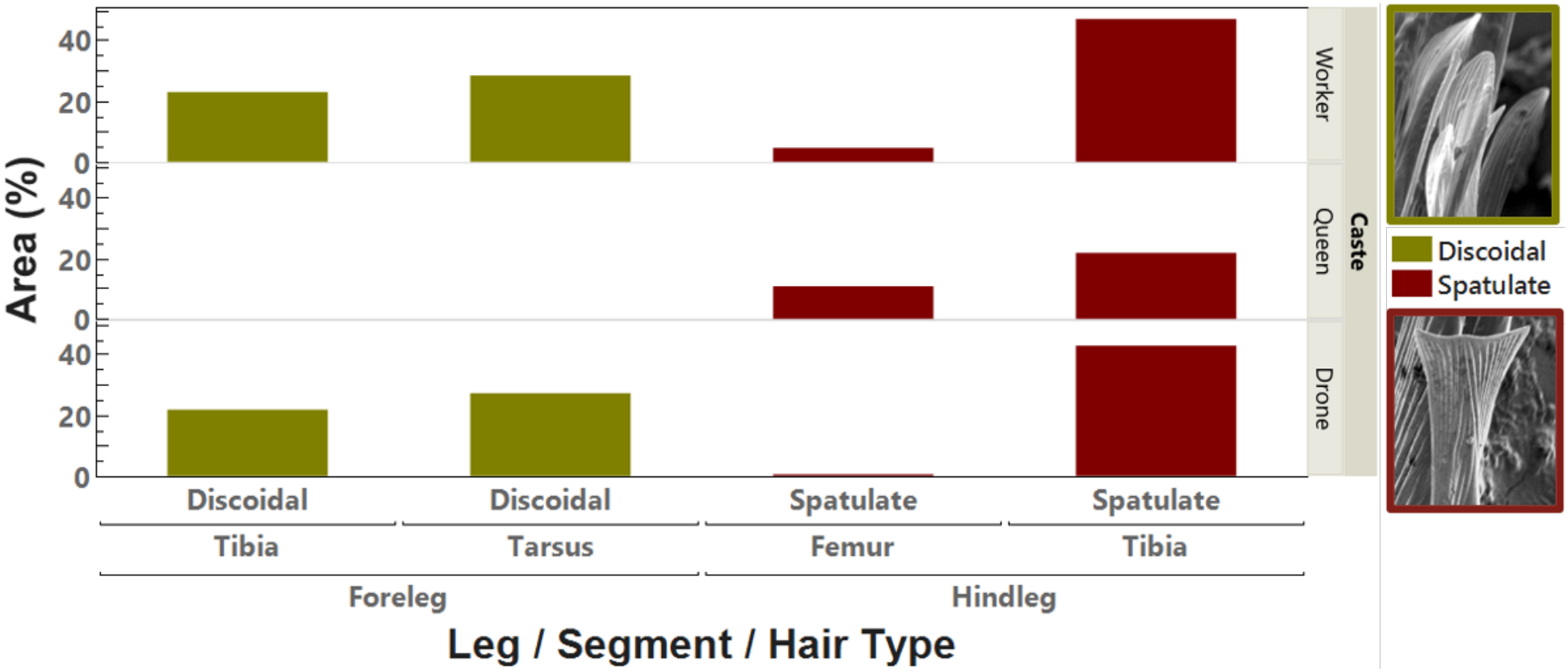
Discoidal and spatulate hair distribution across the foreleg and hindleg of the three castes.

#### 5.2.5 Pyriform Hairs

Pyriform hairs occur in all castes and are found in nearly all leg segments – but occupy less than 3% of the surface area, as shown in Figure 20. Further, these hairs are found exclusively near the joints, suggesting their role in enabling articulation, possibly pointing at a tribological function. These are, as mentioned previously, the shortest hairs found on the legs of *Apis mellifera* in this work, and may be argued to be not hair-like, and instead more like protrusions [41], but their high aspect ratios and proximity to other hairs strongly advocate for their treatment as hairs.

**Figure 20.**
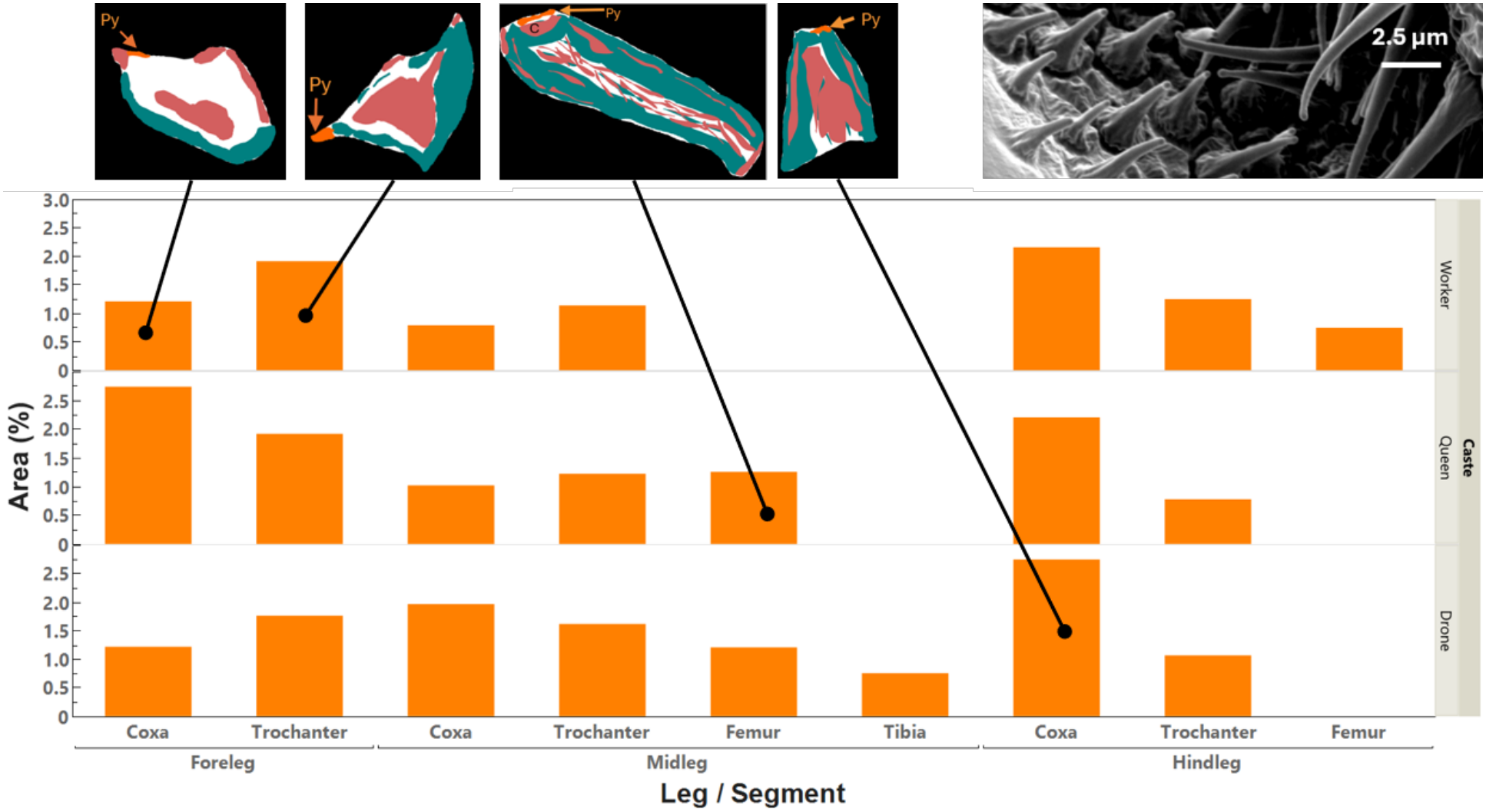
Distribution of pyriform hairs across leg segments and castes. Inset images show how pyriform hairs are always localized near the joints and characterized by their very short length and pear-like shape.

## 6. Discussion

### 6.1 Workers, Hair Morphology and Pollen Collection

Workers are the only caste that collects pollen, so one might expect their legs to have specialized hair morphologies and distributions associated with this function. Revisiting the hair morphotypes on workers’ legs (Figure 21) shows that the coxa, trochanter and femur have similar distributions of morphotypes on medial and lateral sides: hairless regions and conical hairs in the center, with plumose hairs along the edges and pyriform hairs at the joints. This pattern is reflected in the queen and drone castes as well, but with plumose hair occurring to a greater extent, with reduction in the hairless region. This suggests that while plumose hairs may have benefits for pollen capture, pollen removal for grooming may be benefited by having fewer branching hairs and more conical hairs and hairless regions.

**Figure 21.**
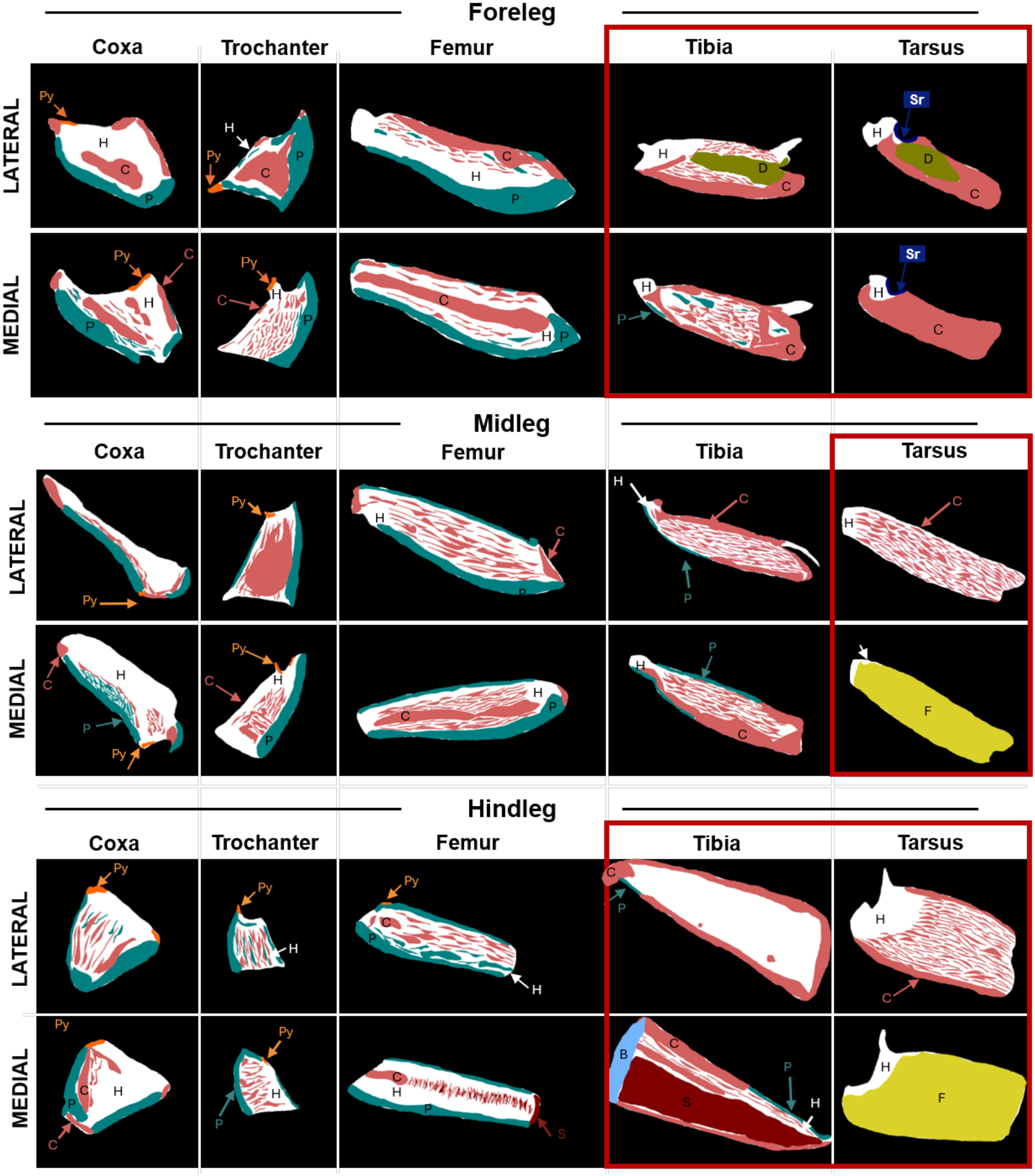
Distribution of hair morphotypes for the worker bee across all five leg segments showing similarities for medial and lateral sides for coxa, trochanter and femur, but significant variations for the tibia and tarsus

Visible differences in the worker – both from other castes, and between the medial and lateral sides are seen in the tibia and tarsus. For the foreleg, the specialized antenna cleaner with its serrated hairs is well known, but this work also reports on discoidal hairs found exclusively on the lateral tibia and tarsus. Given the importance of the forelegs in scrabbling pollen, discoidal hairs on the lateral tarsus and tibia may serve the function of contact adhesion with surfaces in the environment, given similar findings for beetles [31], though more work is needed to test this hypothesis for *A. mellifera*.

The flat hairs found on the medial tarsus of the midleg and hindleg suggest that this morphotype is specialized for particle removal via combing from conical hairs. The hairless region on the lateral tibia of the hindleg allows for the storage of the pollen basket, while the hindleg medial tibia with specialized blade-like hair is used for pollen packing. Spatulate hair, which are only found on the hindleg, and primarily on the medial tibia, are likely not adapted for pollen collection, given their occurrence on the queen and drone bees on the same segment with similar coverage. Similar hairs have been reported in the literature in a range of different bee species. Koch et al. [42] observed that honeybees and bumblebees (Bombus terrestris) use their hindlegs to clean their wings, subsequently removing accumulated pollen by rubbing their hindlegs together or transferring it into their corbiculae (pollen baskets). Similarly, Rozen [43] proposed that spatulate hairs could facilitate the removal of pollen and other particles through repeated sweeping movements of the hindlegs across the wing surfaces. These observations suggest that spatulate hairs could contribute to wing cleaning through the mechanical interaction between the hairs and the wing surface.

Taken together, the eight morphotypes on the legs of worker bee, along with the hairless regions, appear to be highly specialized for particle capture (plumose and conical hair), grooming – which is derived from interactions between morphotypes and/or organs (serrated for the antenna, flat for conical, and spatulate for wings), compacting (blade-like) and storage (hairless and slender). These findings suggest opportunities for exploring the bio-inspired design of hair-like materials for particle trapping, retention, transfer and storage.

### 6.2 Shared Morphotypes and Functions

Queens and drones do not collect pollen, but they share most hair morphotypes with workers. Table 1 compares the percentage area coverage of each of the hair morphotypes across all legs. Conical, spatulate, pyriform and serrated hairs (highlighted rows in Table 1) are found on all three castes, with similar area coverage, suggesting these three hairs have functions beyond pollen collection. Conical and pyriform hairs have been implicated with mechano-sensing, spatulate hairs with cleaning from surfaces (such as wings), and serrated hairs with cleaning of antennae.

**Table 1.** Comparison of morphotype presence across all three castes – the numbers are area coverage percentage across all leg segments (medial and lateral)

| **Category** | **Morphotype** | **Worker** | **Queen** | **Drone** |
|---|---|---|---|---|
| Hairless | - | 42.8 | 14.9 | 15.7 |
| Slender | Conical | 29.2 | 35.6 | 31.5 |
|  | Flat | 6.3 | 3.1 | 0 |
|  | Spatulate | 1.7 | 1.1 | 2.9 |
|  | Discoidal | 1.7 | 0 | 3.2 |
| Branched | Plumose | 17.2 | 44.4 | 44.3 |
|  | Pectinate | 0 | 0 | **1.6** |
| Specialized | Serrated | 0.2 | 0.2 | 0.1 |
|  | Blade-like | **0.3** | 0 | 0 |
|  | Pyriform | 0.6 | 0.6 | 0.7 |

Table 1 also identifies two morphotypes that are unique to just one caste – highlighted in bold red. These are the blade-like hairs only found on the worker, and the pectinate hairs only found on drones. The blade-like hairs are associated with pollen packing – a function irrelevant to the queen and drone. The pectinate hairs are associated with adhesion on the queen’s abdomen during mating and as such are only found on the drone. Lastly, while all three castes share plumose hairs and also have significant hairless regions, workers have nearly three times the hairless area of the other castes, and a third of the plumose hair coverage. This suggests that plumose hairs may actually be detrimental for pollen collection, perhaps in the context of grooming. This work thus provides a particularly compelling example of how a study of hair morphology and its anatomical distribution may reflect caste-specific specialization – and forms the basis for the exploration of bio-inspired designs of hair-like materials for a range of applications.

## 7. Conclusions

This work identified nine distinct morphotypes of hairs and argued for a classification of these morphotypes into three main categories: slender, branched, and specialized. A total of over 1000 SEM images were taken of these morphotypes and are available for further study. These morphotypes were mapped onto the lateral and medial sides of segments on all three legs of all three castes and used to compute area coverage percentages and analyzed to identify key insights that may suggest further studies in evolution and phylogeny, structure-function relationships, and bio-inspired design.

With regard to evolution and phylogeny, the significant presence of plumose and conical hair, which together cover most of the area of the bee legs, suggests that these are the two foundational morphotypes in *Apis mellifera* and likely to be found in closely related species. The specialized hair morphotypes have very localized distributions and are strongly indicative of their functional benefits – and as such, represent design principles for bio-inspired design for engineering applications, particularly concerning particle control and management. The specialization of hair morphotypes beyond conical (slender) and plumose strongly suggests specific functional advantages that these adaptations enabled, with more work needed to translate these into models and physical prototypes that can enable studies to test their hypothesized benefits.

This work leaves several open questions unresolved. How does the diversity of hair morphotypes on *Apis mellifera* compare with other bee species? Does hair morphotype diversity correlate with the degree of generality for pollen collection? What is the basis for modifications made to the tips of slender hair and how do they influence pollen interactions, aerodynamics, thermal management and other functions commonly attributed to hairs? Why is so much of the area of the worker bee’s legs hairless in comparison to the queen and drone? To quote Maeterlinck, writing over a century ago, “beyond the appreciable facts of their life we know but little of the bees. And the closer our acquaintance becomes, the nearer is our ignorance brought to us of the depths of their real existence [44].”

## 8. Supplementary Materials

Over 1000 SEM images are available on data.mendeley.com using the DOI: 10.17632/fhxj6c8tgv.1 (Link: https://data.mendeley.com/preview/fhxj6c8tgv?a=5a1ebcdb-74ba-4306-aac3-bddd66e0f7aa). Supplementary figures cited here are available in Supplementary Materials document. Any additional data will be made available upon request to the corresponding author.

## 9. Acknowledgments

The authors would like to thank Dr. Cahit Ozturk, Bee researcher at Arizona State University for supplying the team with specimens and sharing insights that supported this work. This work was partially supported by the U.S. Department of Army via the SCALE program under the agreement number W52P1J-22-9-3009. Additional support was provided by the Ira A. Fulton Schools of Engineering at Arizona State University.

## 10. Generative AI Declaration

No generative AI tools were used for any aspect of this work, including planning, execution, writing and editing.

---

**Appendix A:** Formal definitions for each of the nine morphotypes.

| **Category** | **Morphotype** | **Definition** |
|---|---|---|
| Slender | Conical | Conical hairs are slender, unbranched hair with circular cross-sections and cone-shaped ends |
|  | Flat | Flat hairs are slender, unbranched hair with elliptical cross-sections and flattened ends |
|  | Spatulate | Spatulate hairs are slender, unbranched hair with crescent shaped cross-sections and spatula-like flared ends |
|  | Discoidal | Discoidal hairs are slender, unbranched hair with elliptical shaped cross-sections and fan-like ends |
| Branched | Plumose | Plumose hairs are feather-like branched hair, with branches emerging in two or more directions from a central shaft, without a clear preference for a certain direction |
|  | Pectinate | Plumose hairs are feather-like branched hair, with branches emerging in a preferred direction |
| Specialized | Serrated | Serrated hairs are unbranched hair with distinct ridges occurring adjacent to the gaps between hairs |
|  | Blade-like | Blade-like hairs are unbranched hair with a shark-fin like shape and a flattened cross-section |
|  | Pyriform | Pyriform hairs are pear-shaped, unbranched hair distinguished by their bulbous base and conical tips |

**Appendix B:** Comparison table for each design feature across morphotypes, with reference figures from the main text.

| **Morphotype** | **Length** |
|---|---|
| Conical | Conical hairs have the largest spread in hair length across all morphotypes, ranging from tens to hundreds of microns |
| Flat | Flat hairs are several hundred microns in length with a narrow range |
| Spatulate | Spatulate hairs have a length range between 100 - 200 microns |
| Discoidal | Discoidal hairs have a length range between 100 - 200 microns |
| Plumose | Plumose hairs are among the longest of hairs on the body, ranging from hundreds of microns to 1 mm |
| Pectinate | Pectinate hairs are approximately 100 microns in length with little variation |
| Serrated | Serrated hairs are approximately 100 microns in length |
| Blade-like | All blade-like hairs are approximately 0.3 mm in length and have a substantial width of approximately 50 microns |
| Pyriform | Pyriform are the shortest hairs found on the body, with lengths under 5 microns |
| **Morphotype** | **Cross-section** |
| Conical | Conical hairs have approximately circular cross-sections |
| Flat | Flat hairs have an elliptical cross-section from base to tip |
| Spatulate | Spatulate hairs have a crescent-shaped cross-section |
| Discoidal | Discoidal hairs appear to have a flattened elliptical cross-section |
| Plumose | Plumose hairs tend to have circular cross-sections in the central shaft that bears the branches |
| Pectinate | The central shaft of pectinate hairs appear to have circular cross-sections |
| Serrated | The cross-section of serrated hairs approaches a semi-ellipse |
| Blade-like | Blade-like hairs, as the name suggests, have a flattened section similar to the blade of a knife |
| Pyriform | The cross-section of pyriform hairs is circular, but varies in diameter from the bulbous bottom to the small conical tip |
| **Morphotype** | **Curvature** |
| Conical | Conical hairs can be either straight or curved, with curvature either occurring along the entire length of the hair or localized towards the end – the longer the hair, the more likely it is to be curved |
| Flat | Flat hairs have a slight, but visible uniform curvature over their entire lengths |
| Spatulate | Spatulate hairs have a uniform curvature that bends the hairs towards the body |
| Discoidal | Discoidal hairs are straight and emerge normal to the cuticle, with slight curvature at the tips only |
| Plumose | Short plumose hairs tend to emerge normal to the body with little curvature, but as hairs get longer, the curvature increases and they tend to have orientations in different directions |
| Pectinate | All pectinate hairs have uniform curvature that follows the direction of the branches |
| Serrated | All serrated hairs have a slight curvature leaning in the same direction to form a comb like structure collectively |
| Blade-like | Blade-like hairs have a slight twist but project vertically at the edge of the tibia with no prominent bending curvature as seen in some other hair morphotypes |
| Pyriform | Pyriform hairs show no clear curvature and project outwards normal to the body |
| **Morphotype** | **Distribution** |
| Conical | Conical hairs tend to have a stochastic distribution, with no clear alignment. Spacing between hairs tends to increase with length. |
| Flat | Flat hairs are arranged in distinctive row-wise or stochastic distributions |
| Spatulate | Spatulate hairs have a triangular tessellation with the longer end of the tips oriented along the tessellation boundaries |
| Discoidal | Discoidal hairs have a near-triangular tessellation distribution |
| Plumose | Plumose hairs have stochastic distributions |
| Pectinate | Pectinate hairs appear to have a square grid-like tesselation |
| Serrated | Serrated hair are distributed along a circular comb edge in an equidistant manner |
| Blade-like | All blade-like hairs are arranged in a row |
| Pyriform | Pyriform hairs have a stochastic distribution |
| **Morphotype** | **Sockets** |
| Conical | Most conical hair emerge from sockets, but this is not always the case – some conical hairs seem to emerge directly from the cuticle |
| Flat | All flat hairs emerge from sockets |
| Spatulate | All spatulate hairs emerge from sockets |
| Discoidal | All discoidal hairs emerge from sockets |
| Plumose | Plumose hairs emerge from sockets |
| Pectinate | Pectinate hairs do not appear to emerge from sockets |
| Serrated | Serrated hair do not emerge from sockets |
| Blade-like | Blade-like hairs appear to emerge from edge sockets |
| Pyriform | Pyriform hairs appear to emerge from the body with no sockets |
| **Morphotype** | **Ridges** |
| Conical | Short conical hairs without curvature demonstrate ridges, but these are otherwise not seen in conical hairs |
| Flat | Ridges are only occasionally found on flat hairs and tend to be for hairs that are stochastically distributed and not for the ones that are in row-wise arrangements |
| Spatulate | Spatulate hairs have very distinctive ridges that run along the entire length and fan outwards in the tip |
| Discoidal | Ridges are very evident in discoidal hair and run along the entire length to the top |
| Plumose | Plumose hairs show no evidence of any ridges |
| Pectinate | Pectinate hairs show no evidence of any ridges |
| Serrated | Serrated hairs are defined by their distinctive ridges that occur adjacent to the gaps between the hairs |
| Blade-like | No ridges are observed on blade-like hairs |
| Pyriform | No ridges are observed on pyriform hairs |
| **Morphotype** | **Branching Pattern (where appropriate)** |
| Plumose | Plumose hairs show no preference in branching for a certain direction – branches tend to emerge at steep angles (to the horizontal) for short hairs and become flatter as hair length increases |
| Pectinate | Pectinate hair show a clear preference for a particular branching direction |

