## Supplementary Figures for "Identification, Classification and Mapping of Hair Morphotypes in the Legs of *Apis mellifera*: A Comparative Study Across Castes"

^2^Chemical Engineering, Arizona State University, Tempe, AZ 85281
^3^Department of Entomology & Plant Pathology, Auburn University, Auburn, AL 36489, USA
*Corresponding author: [dpbhate@asu.edu](mailto:dpbhate@asu.edu)

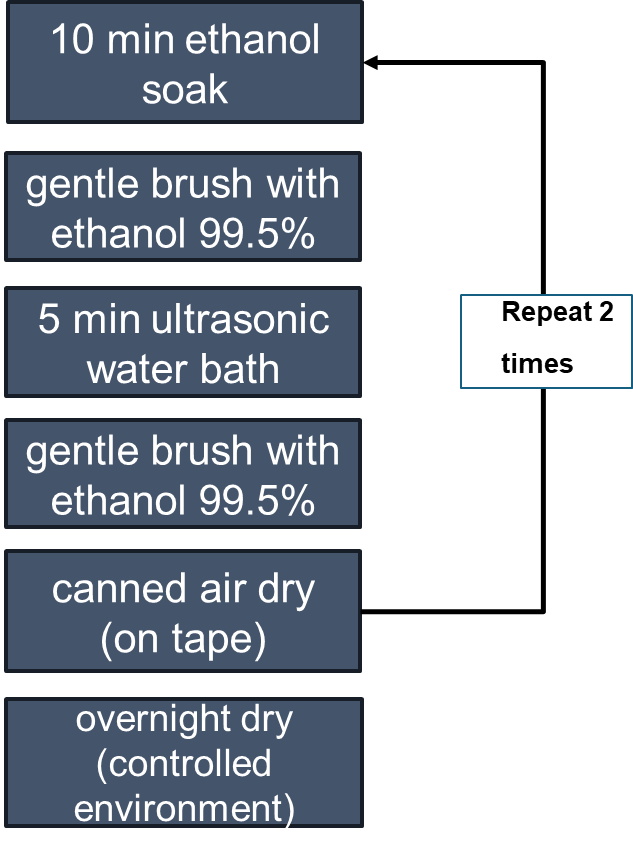

(a)

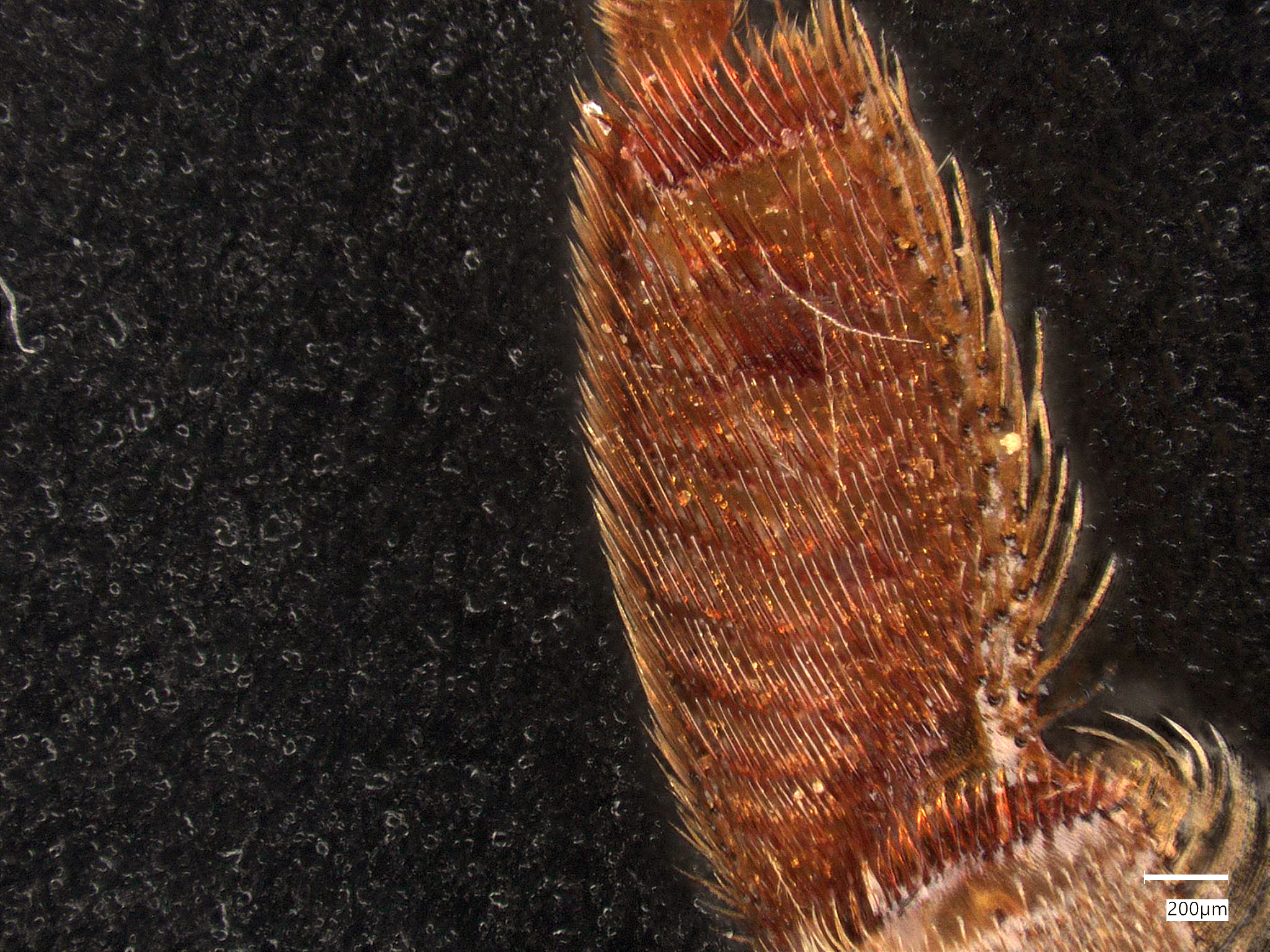

(b)

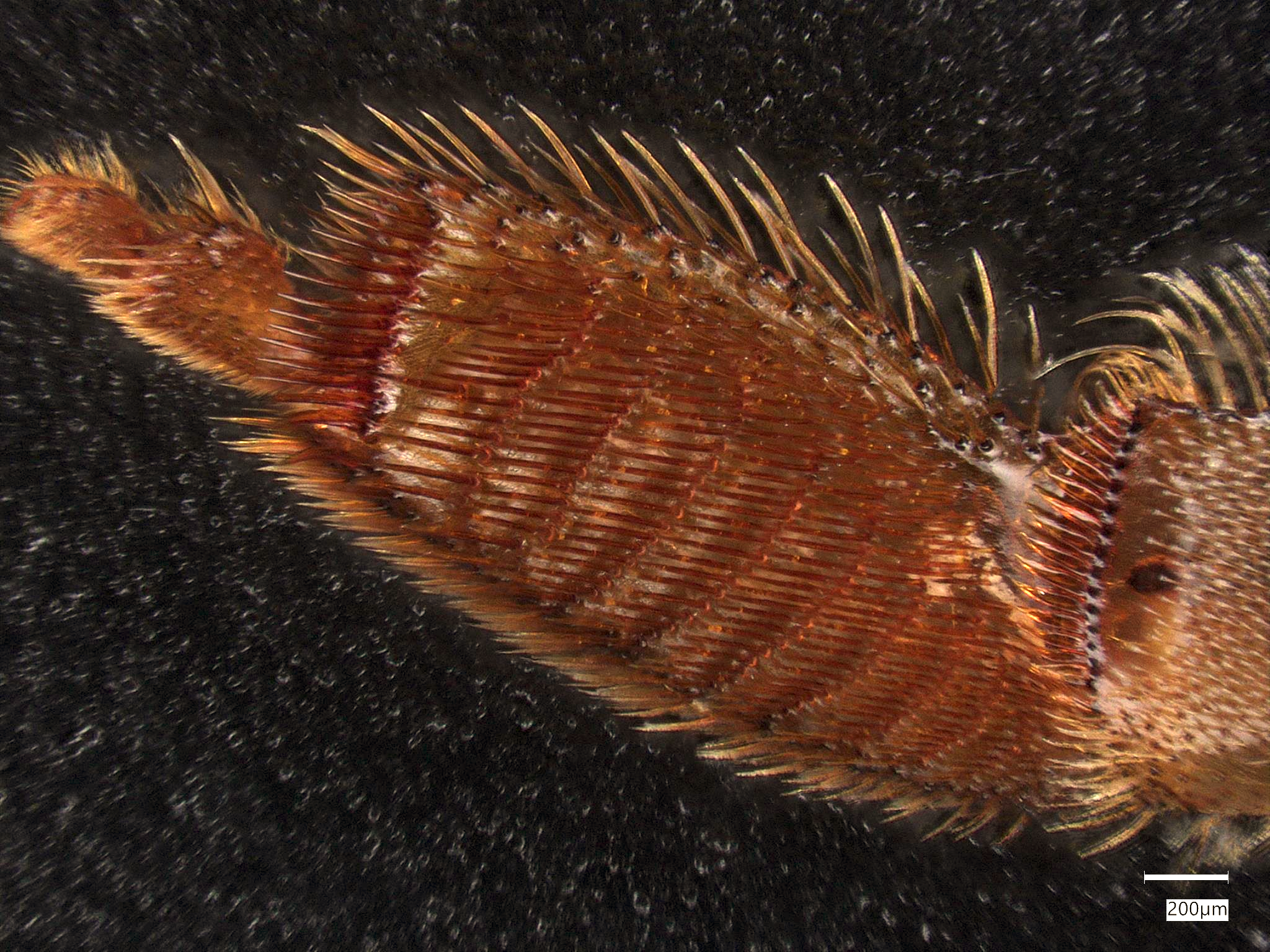

(c)

**Figure S1.** (a) Six-step cleaning method developed for this work, (b) digital microscope image of hair on the leg before, and (c) after this cleaning approach was implemented, showing satisfactory removal of organic residue with no visual damage to hair or underlying cuticle.

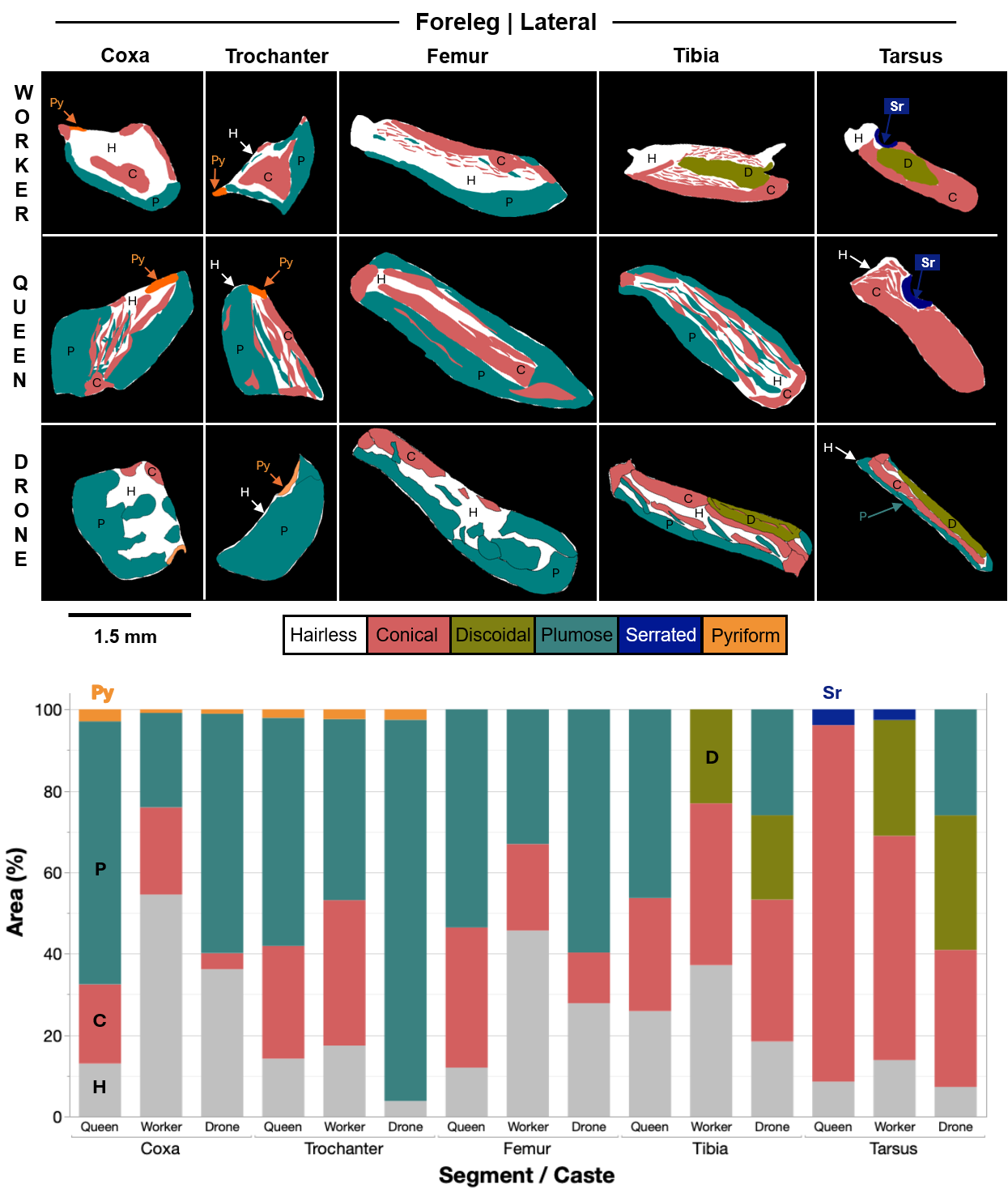

(a)

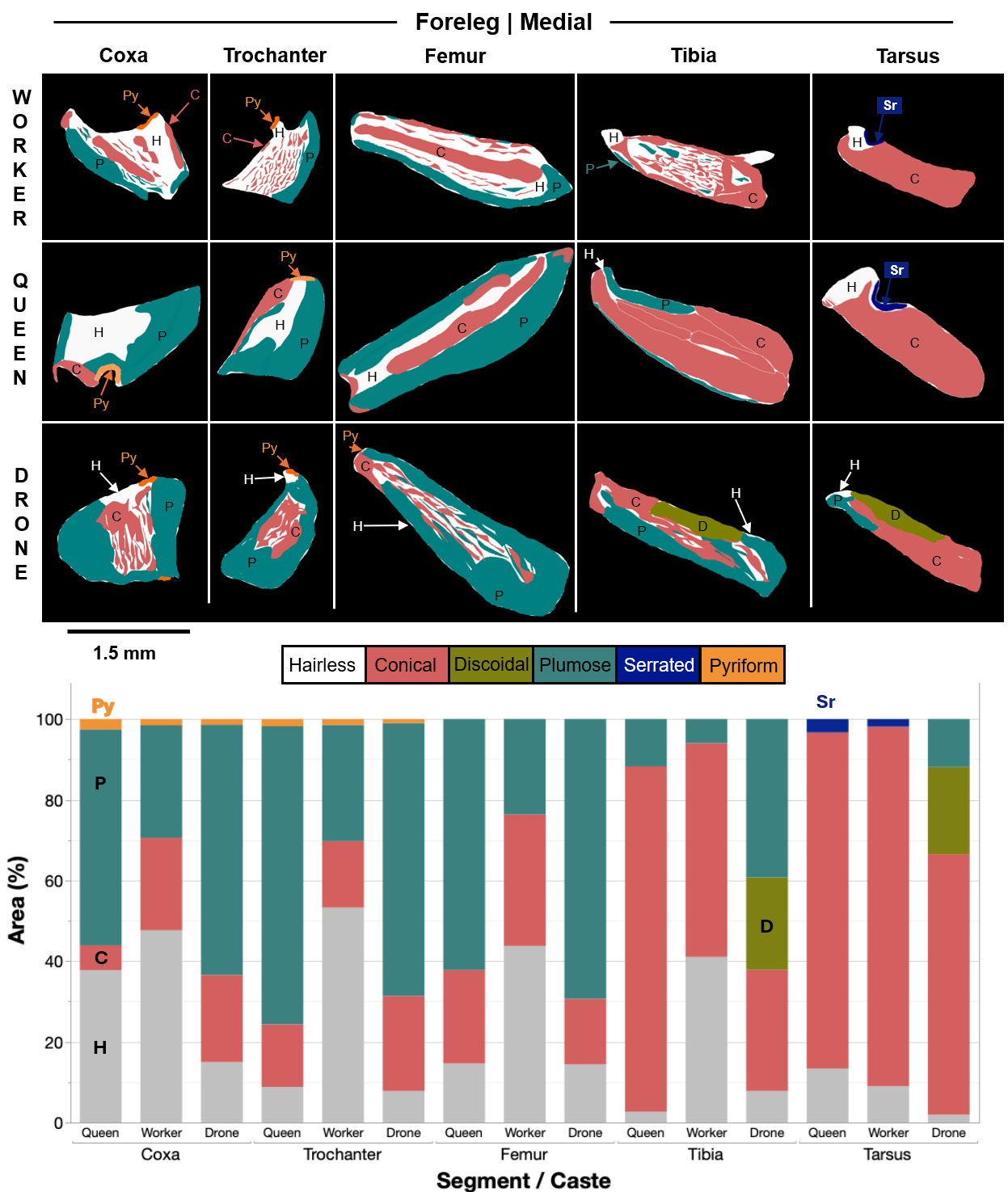

(b)

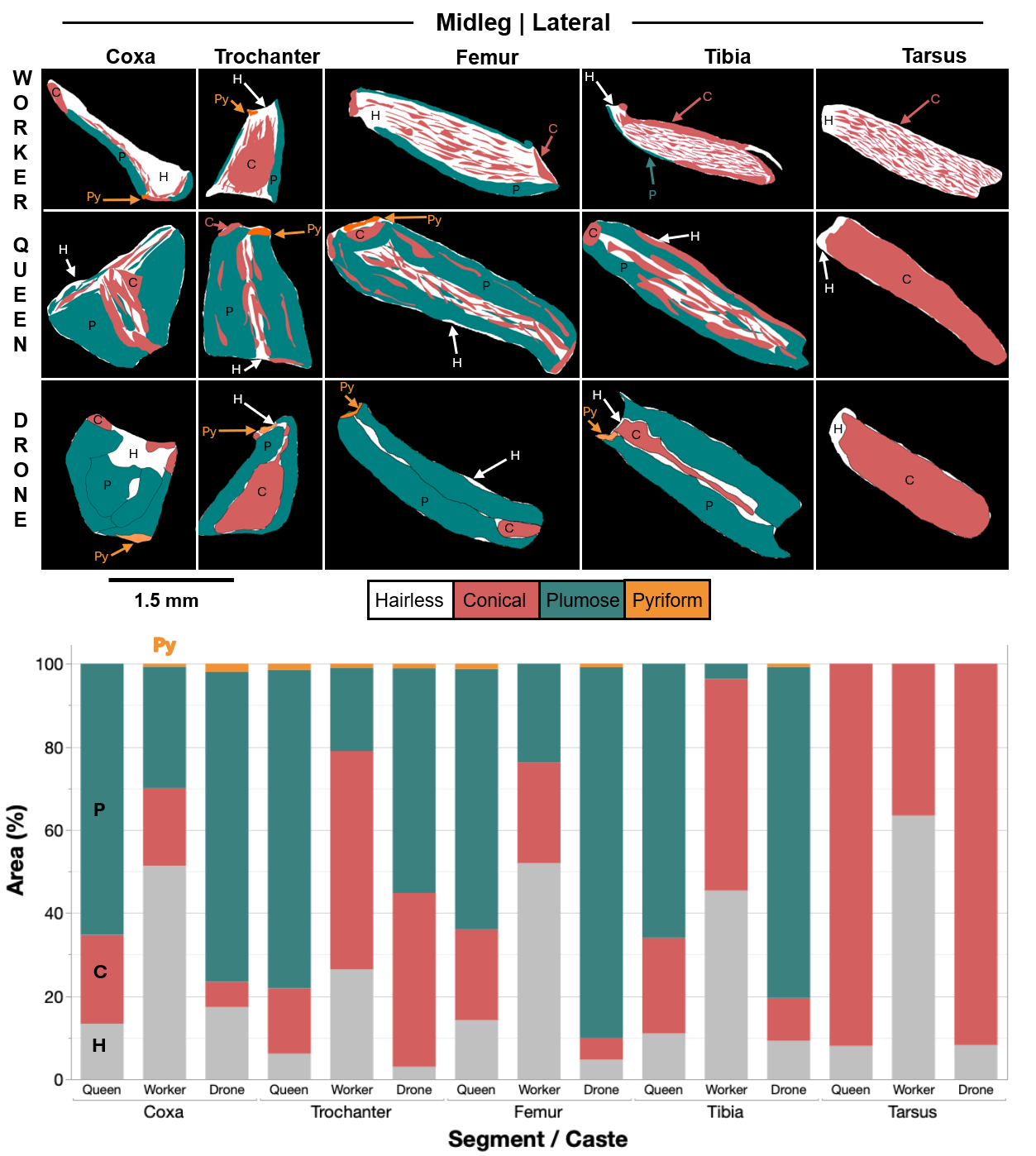

(c)

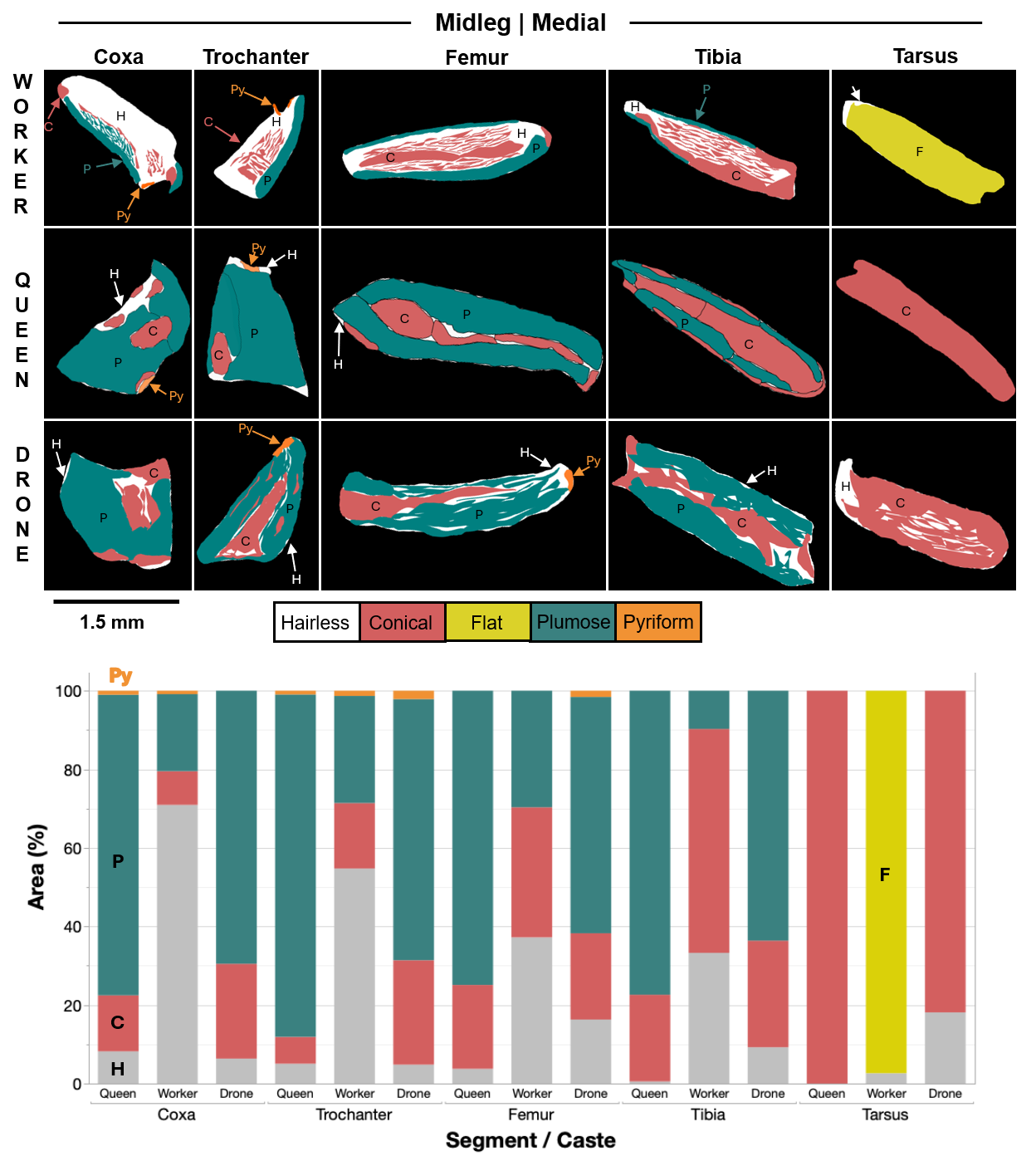

(d)

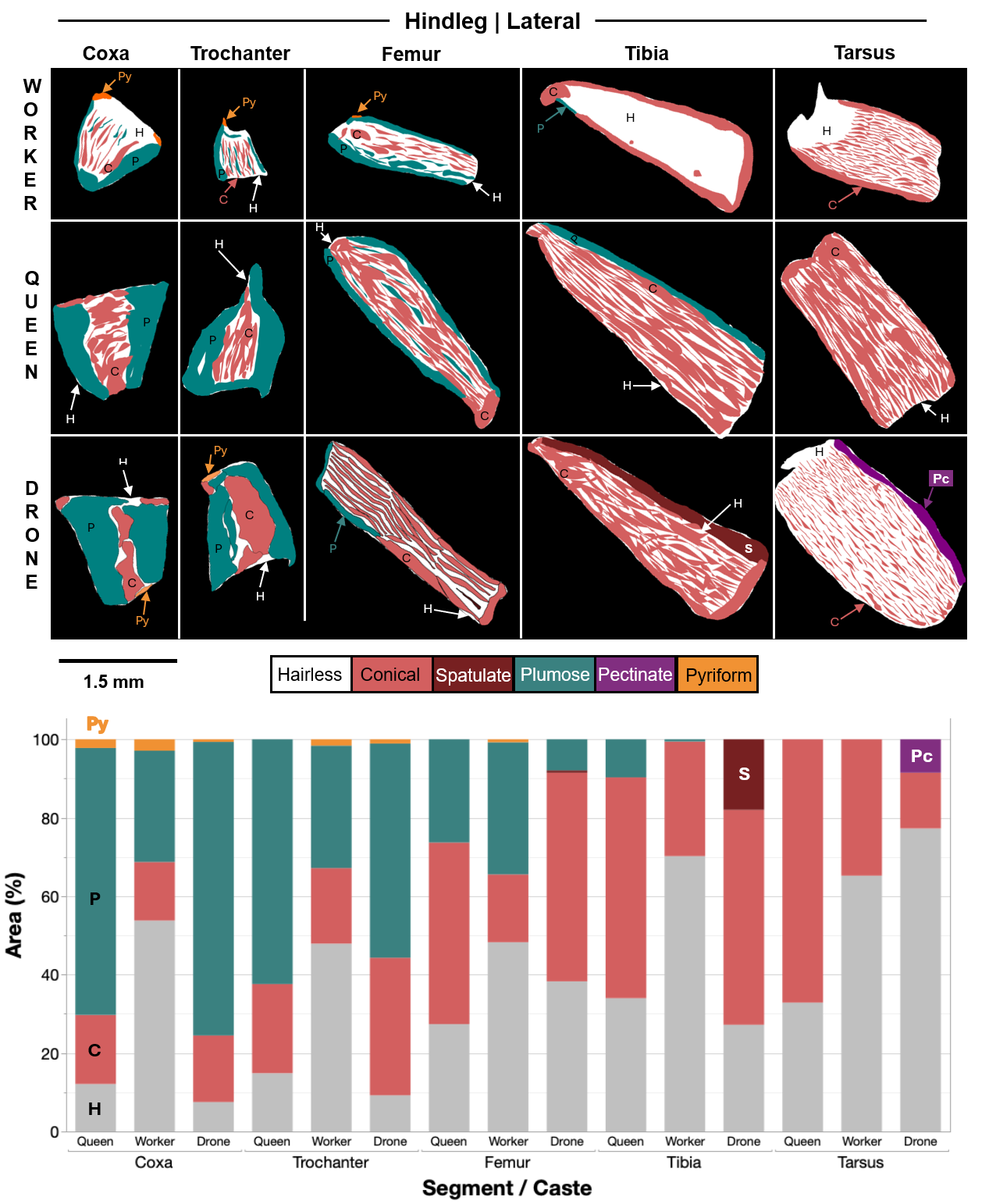

(e)

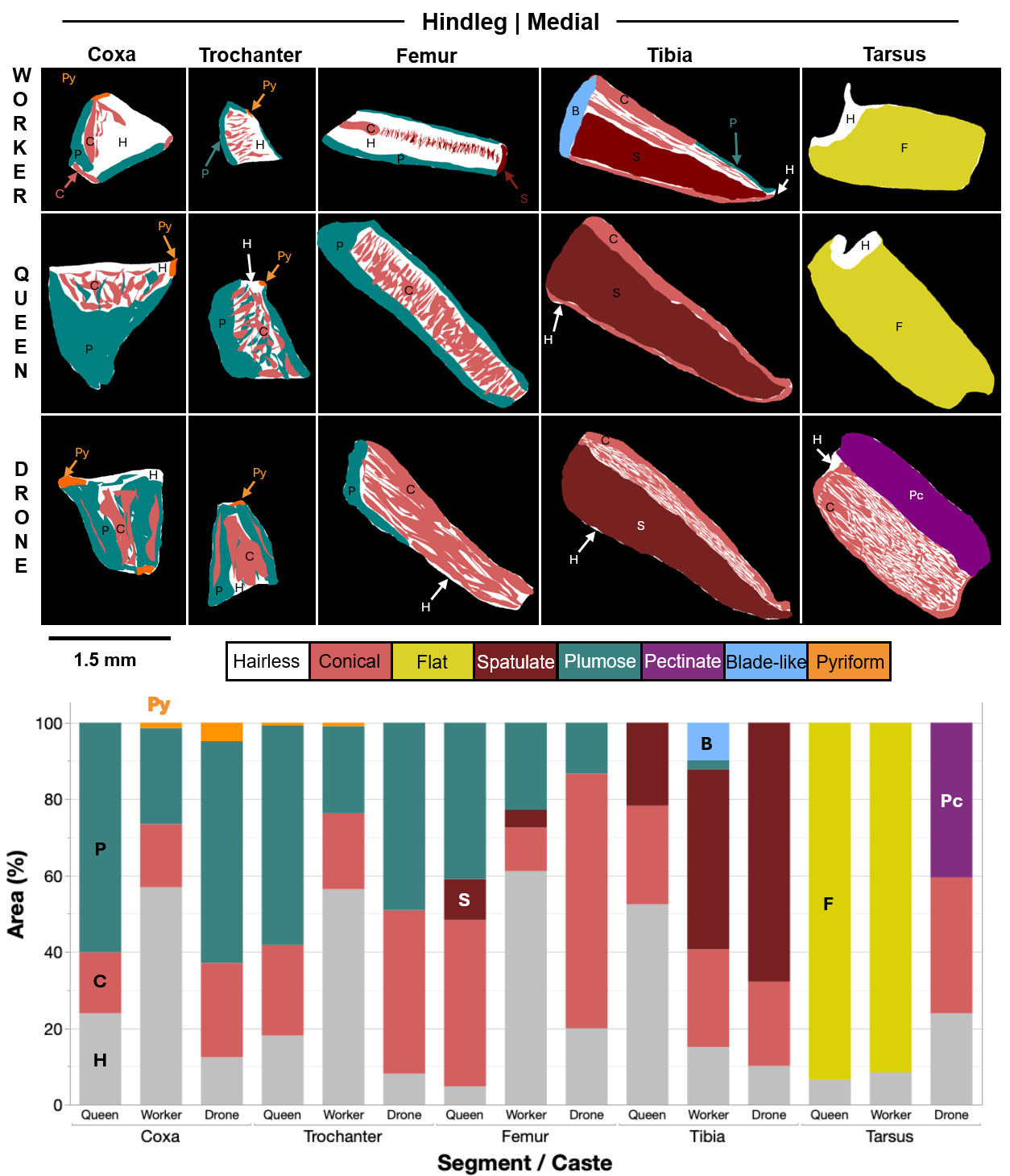

(f)

**Figure S2.** Hair morphotype maps for the legs of *Apis mellifera* across all three castes, showing both the spatial map and the percentage area covered by each morphotype (including hairless as a type) for (a) lateral foreleg, (b) medial foreleg, (c) lateral midleg, (d) medial midleg, (e) lateral hindleg, and (f) medial hindleg.
